# METTL5 regulates polyamine levels in response to S-adenosylmethionine availability

**DOI:** 10.64898/2026.12.10.773101

**Authors:** Clara D. Wang, Ashton Bollinger, Renee Pascoe, Eddy Tzintzun-Tapia, Yoska Guta, Zaharaa Altwaij, Ta’Aliyah M. Jones, Ryan D. Sheldon, Sigrid Nachtergaele

## Abstract

The RNA methyltransferase METTL5, in complex with its binding partner TRMT112, installs the sole N6-methyladenosine (m^6^A) on 18S rRNA. However the function of METTL5 and the 18S rRNA m^6^A site remain elusive. While METTL5 loss of function has been linked to altered protein translation and changes in mitochondrial function, stress responses, and metabolism, previous studies have come to varying conclusions as to the direction, severity, and mechanisms of these changes. Hypothesizing that metabolic changes could underlie multiple reported METTL5 phenotypes, we performed an unbiased metabolomics screen using cell lines with varying levels of METTL5 expression and activity. We identified an unanticipated link between METTL5 and polyamines, small organic cations with wide ranging cellular functions. METTL5 knockout or catalytic inactivation reduced the levels of putrescine, spermidine, N-acetylputrescine, and N1-acetylspermidine, while elevated METTL5 expression increased them, indicating bidirectional, catalytic activity-dependent regulation. Additionally, METTL5 protein expression decreased upon depletion of methionine or S-adenosylmethionine (SAM), the substrate for the METTL5 methyltransferase reaction and a critical precursor for polyamine synthesis. Our findings suggest that METTL5-mediated methylation serves as an indicator of cellular methionine or SAM levels, thereby modulating downstream polyamine synthesis. More broadly, this suggests that both methionine metabolic regulation and polyamines may represent previously unidentified players in METTL5-associated phenotypes.

## Introduction

Chemical modifications to RNA molecules are critical for their structure, stability, processing, and cellular functions [1–4]. Eukaryotic ribosomal RNA (rRNA) carries many chemical modifications including pseudouridine, 2’O-methylation, N7-methylguanosine, N1-methyladenosine, N6,6-dimethyladenosine, and N6-methyladenosine (m^6^A)[5]. These modifications are installed throughout rRNA transcription, processing, and maturation, during which rRNA precursors move through the nucleolus, nucleus and cytoplasm before becoming incorporated into mature ribosomal subunits. While rRNA modifications were thought to occur at high stoichiometry and serve primarily static, structural roles in ribosomes, these assumptions have been questioned in recent years [6,7]. For instance some rRNA modifications are substoichiometric and potentially dynamic, and they can tune the fidelity and efficiency of protein translation. Despite significant advancements in the ability to map and characterize RNA modifications, disentangling which rRNA modifications have specific regulatory functions and which serve structural roles remains challenging, and thus the functions of many rRNA modifications remains elusive.

Though m^6^A is a prevalent mRNA modification, only two m^6^A sites are found on rRNA: one on 18S rRNA and one on 28S rRNA. The location of the 18S rRNA m^6^A near the decoding center is particularly intriguing [8], but its role in translation regulation remains unclear. 18S rRNA m^6^A is installed by methyltransferase-like protein 5 (METTL5), in complex with its stabilizing cofactor, multifunctional methyltransferase subunit TRM112-like protein (TRMT112) [9–16]. METTL5 activity on 18S rRNA is broadly conserved across multicellular eukaryotes but is not present in yeast, consistent with the fact that yeast 18S rRNA is not m^6^A methylated [17]. Starting prior to the discovery of its activity, loss of function mutations in *METTL5* were identified in children born with intellectual disability and other neurodevelopmental defects [18–25]. Recent work in human induced pluripotent stem cell-derived cortical organoid models demonstrates that loss of METTL5 impairs neural progenitor cell proliferation, at least in part due to dysregulated oxidative phosphorylation [26]. Conversely, elevated *METTL5* expression is broadly observed in multiple cancers and has been linked to elevated cell proliferation, metabolic alterations, and increased resistance to cell death programs including ferroptosis and autophagy [12,27–34]. To date, 18S rRNA is the only widely agreed target of METTL5 methyltransferase activity so it is presumed that these loss- and gain-of-function phenotypes are the result of altered rRNA methylation, but the mechanisms remain unclear.

While loss of METTL5 does not affect 18S rRNA processing or stability [9], experiments to measure how METTL5 depletion impacts translation have come to conflicting conclusions across different cell lines and model organisms. In some cases, METTL5 knockout results in moderate, global depression of translation [11,12,26,35], while in other studies effects are only observed on specific transcripts [13,15,16,36]. Similarly, the effects of loss or gain of METTL5 on cell proliferation vary [9,12,13,27,30,31], and while multiple studies have linked METTL5 to regulation of mitochondrial function, metabolism, ferroptosis, and oxidative stress responses, the mechanisms and functional consequences vary by system [13,15,26–30,37–44]. Therefore overall, the functions of METTL5 and the 18S rRNA m6A site in protein translation and downstream cellular processes remain unclear.

Despite multiple proposed mechanisms, persistent themes have emerged linking METTL5 to neurodevelopment, mitochondrial function, and oxidative stress response pathways. Because all of these processes are intimately linked to metabolism and differences in cellular metabolic profiles could conceivably underlie the differences in phenotypes observed across studies, we undertook an unbiased study of METTL5-mediated regulation of metabolism. Through a metabolomics-based approach, we identified an unexpected link between METTL5 and polyamine metabolism. Polyamines are organic polycations essential for cell growth and are frequently hijacked by cancer cells to support rapid proliferation [45,46]. We specifically found that METTL5 bidirectionally regulates the levels of putrescine, spermidine, N-acetylputrescine, and N1-acetylspermidine in a catalytic activity-dependent manner. Though we do not detect METTL5-dependent changes in polyamine biosynthesis enzymes, the polyamine catabolic enzyme spermidine/spermine N1-acetyltransferase 1 (SAT1) decreased in METTL5 knockout (KO) cell lines, indicating that the feedback mechanisms that tightly regulate cellular polyamine levels remain intact. In the absence of a clear link to translation of relevant factors we turned our focus to methionine metabolism, a pathway intimately linked to both METTL5 and polyamines. S-adenosylmethionine (SAM) is the a methyl donor in the METTL5-mediated methyltransferase reaction, and polyamine biosynthesis uses decarboxylated SAM (dcSAM) as a carbon source.

We find that methionine and SAM depletion reduce METTL5 protein levels, suggesting that METTL5 KO cells may incorrectly sense SAM depleted conditions, and therefore reduce polyamine synthesis to mitigate SAM consumption. Overall, our results reveal a novel function for METTL5 as a sensor of methionine metabolism, which could play a critical role in cellular changes that have been observed with gain and loss of METTL5 function in a variety of biological settings.

## Results

### Generation of 293 Flp-In METTL5 KO and rescue cell lines

To explore the effects of METTL5 depletion in a highly controlled manner, we generated METTL5 KO and rescue lines in 293 Flp-In (293) cells, validated by western blot and PCR of genomic DNA (Fig. 1A, Supp. Fig. 1A). We then introduced 2xFLAG-tagged METTL5 rescue constructs into the Flp-In locus of two of the 293 METTL5 KO clones (KO1, KO2), including wild type METTL5 (WT), a catalytically inactive mutant in which Pro127 and Pro128 have been mutated to Ala (2A), and two METTL5 mutations identified in patients with intellectual disabilities (G61D and D121G; Fig. 1B, Supp. Fig. 1B) [18,19] .To clearly distinguish cell lines and knockout clones, we will hereafter refer to these cell lines as 293 METTL5 KO1, 293 METTL5 KO1 + WT (clone KO 1 rescued with 2xFLAG-METTL5 WT), 293 METTL5 KO1 + 2A (clone KO1 rescued with 2xFLAG-METTL5 2A), with similar naming conventions for cell lines generated from the second clone, 293 METTL5 KO2. 2xFLAG-METTL5 WT and 2xFLAG-METTL5 2A were expressed at near physiological levels, while the expression level of the patient variants was lower. To further validate these cell lines, we isolated the 40 nucleotide RNA fragment flanking the 18S rRNA m^6^A1832 and quantified m^6^A methylation by liquid chromatography coupled to tandem mass spectrometry (LC-MS/MS) [13]. METTL5 KO depleted m^6^A at A1832, which was successfully rescued by 2xFLAG-METTL5 WT but not by the catalytically inactive 2xFLAG-METTL5 2A, as expected (Fig. 1C).

**Figure 1.**
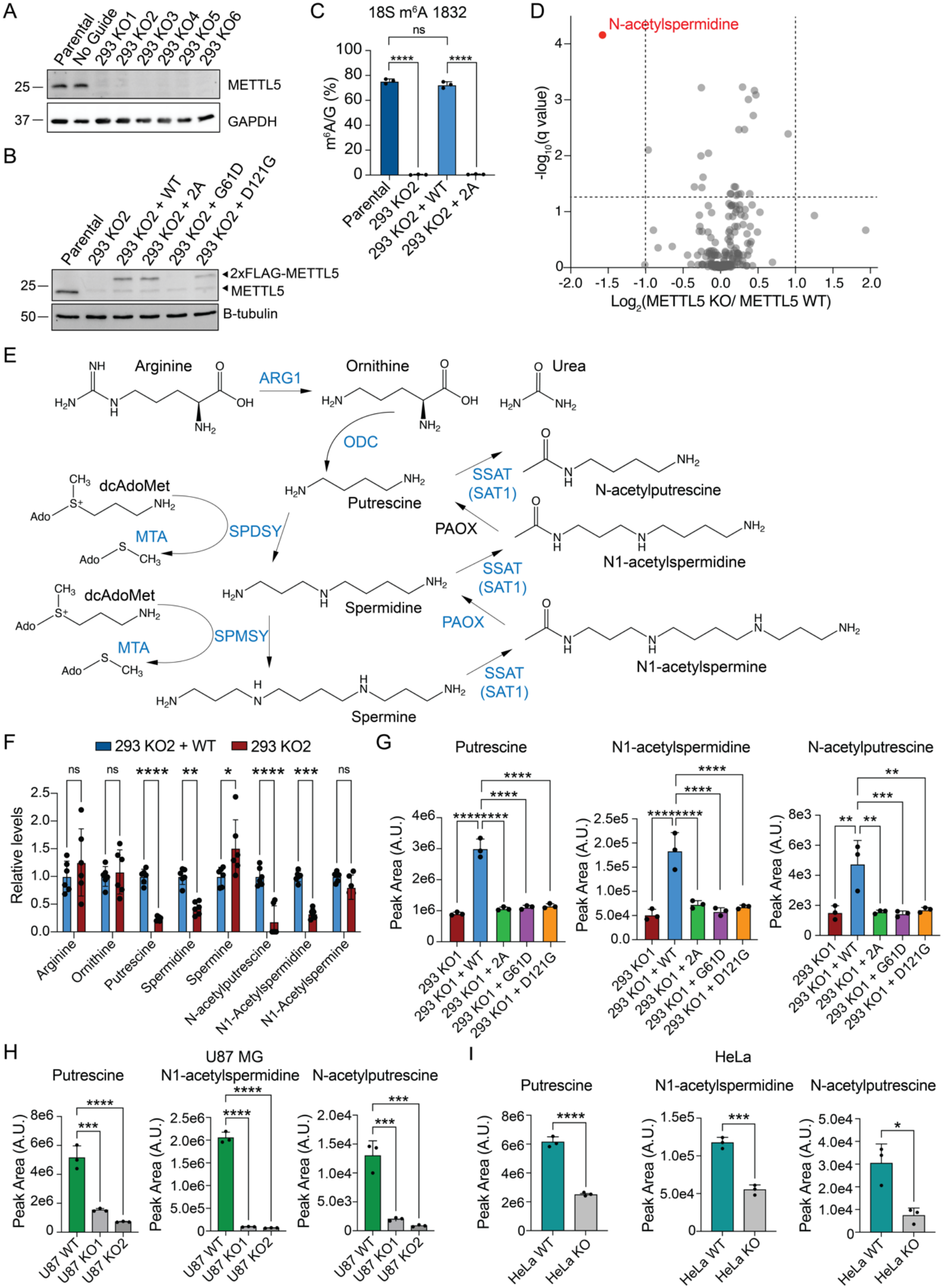
METTL5 depletion leads to reduced polyamine levels. (A) Western blot analysis of METTL5 protein expression in Parental 293 cells, a no-guide control line (transfected with a plasmid lacking guide RNAs), and 6 METTL5 KO clones. GAPDH serves as a loading control. (B) Western blot analysis of METTL5 protein expression in Parental 293, METTL5 KO2, and KO2 rescue lines expressing 2xFLAG-METTL5 WT, catalytically inactive METTL5 (2A), or patient-derived variants G61D and D121G. β-tubulin serves as a loading control. (C) LC-MS/MS of m^6^A levels normalized to guanosine of a 40mer RNA fragment surrounding the 18S m^6^A site isolated from 293 Parental, METTL5 KO2, KO2 + WT, and KO2 + 2A cell lines. Analyzed by one-way ANOVA with Bonferroni multiple comparisons test for selected pairs (*n* = 3). (D) Volcano plot of metabolite differences between 293 METTL5 KO2 and KO2 + WT cells after 24 h labeling with ¹³C-glucose. Total metabolite pool sizes are shown. Each point represents one metabolite. Dashed lines mark the thresholds of |log2 fold change| = 1 and q = 0.05. *n* = 3 biological replicates per group. (E) Schematic of the polyamine metabolic pathway. (F) Polyamine levels in 293 KO2 + WT and KO2 cells after 24 h ¹³C-glucose and ¹³C-glutamine labeling. Total metabolite pool sizes are shown normalized to the mean of the KO2 + WT group. Analyzed by unpaired two-tailed t-test for each polyamine (*n* = 3). (G) Putrescine, N1-acetylspermidine, and N-acetylputrescine levels in 293 KO1 and KO1 + 2xFLAG METTL5 rescue lines. Analyzed by one-way ANOVA with Dunnett’s multiple comparisons test, comparing each to KO1 + WT (*n* = 3). (H) Putrescine, N1-acetylspermidine, and N-acetylputrescine levels in U87 WT, KO1, and KO2 lines. Analyzed by one-way ANOVA with Dunnett’s multiple comparisons test, comparing each to WT (*n* = 3). (I) Putrescine, N1-acetylspermidine, and N-acetylputrescine levels in HeLa WT or KO lines. Analyzed by unpaired two-tailed t-test (*n* = 3). Total metabolite pool sizes are shown. Bars show mean ± s.d. ****p < 0.0001, ***p < 0.001, **p < 0.01, *p < 0.05; ns, not significant.

### METTL5 KO reduces levels of specific polyamines

Previous studies have linked METTL5 KO to altered cell proliferation, mitochondrial function, ferroptosis, autophagy, and oxidative stress responses [12–14,16,26–31,47]. Given the ubiquitous influence of cellular metabolic state on these processes, we opted to directly measure metabolic changes in METTL5 KO cells. We performed a broad metabolomics screen to determine how specific metabolites and flux through metabolic pathways are affected by METTL5 depletion. We used ^13^C-based stable isotope labeling of glucose and glutamine to track metabolites in 293 METTL5 KO2 and KO2 + WT cells after 2, 4, 8, and 24 hours of labeling.

While the majority of metabolites measured exhibited no significant changes in abundance, the levels of polyamines N-acetylspermidine and N-acetylputrescine were reduced in 293 METTL5 KO2 cells compared to KO2 + WT cells across all time points (Fig. 1D,E; Supp. Table 1). To further investigate this finding, we performed targeted analysis of a panel of polyamines after 24 hours of labeling (Fig. 1F, Supp. Table 1). In this and follow up, non-isotope labeled analyses, METTL5 KO and mutant cell lines had significantly reduced levels of putrescine, spermidine, N-acetylputrescine, and N1-acetylspermidine compared to METTL5 KO + WT rescue and parental cells (Fig. 1F,G; Supp. Fig 1C,D; Supp. Table 2). These analyses confirmed that METTL5 KO causes reduced levels of polyamines in multiple clonal backgrounds and that this phenotype depends on METTL5 catalytic activity, as the inactive variant (METTL5 2A) mimicked METTL5 KO cells. Similarly, we did not see restoration of polyamine levels when METTL5 patient mutation constructs were used for rescue, though the low expression of these variants confounds these results (Fig. 1B,G).

Previous work has demonstrated that the consequences of METTL5 KO can vary across cell lines, so we turned to additional cell lines to further test the polyamine phenotype. We generated METTL5 KO clones in U87 MG (U87) glioma cells and confirmed that both METTL5 expression and 18S rRNA m^6^A1832 levels were reduced in our knockouts via western blotting and LC-MS/MS, respectively (Supp. Fig. 1E, F). We then analyzed the polyamine panel in the U87 METTL5 KO cells and in cervical cancer HeLa METTL5 KO cells established in our previous work [13] and found similar trends. While the overall abundances of different polyamines varied between cell lines, loss of METTL5 universally reduced putrescine, spermidine, N-acetylputrescine, and N1-acetylspermidine levels in the three cell lines (Fig. 1H,I, Supp Fig. 1G,H). Furthermore, these polyamines were similarly reduced in supernatant media of 293, U87, and HeLa METTL5 KO cells (Supp. Fig. 1I-K), suggesting that the reduction in cellular polyamine levels was not caused by elevated polyamine export. Together, these results suggest that METTL5 is a regulator of polyamine metabolism in multiple cell lines.

### METTL5 overexpression increases cellular polyamine levels

To determine whether the effect of METTL5 on polyamines is bidirectional, we stably expressed 2xFLAG-METTL5 WT and 2A in 293 Flp-In parental cells. 293 Flp-In METTL5 overexpression cells had a modest 1.5-fold increase in METTL5 expression relative to 293 Flp-In parental cells (Fig. 2A). Consistent with previous reports that the 18S rRNA m^6^A 1832 is fully methylated (or nearly so) under standard culture conditions, we did not observe further elevated 18S rRNA m^6^A methylation in either METTL5 WT or 2A overexpression cells (Fig. 2B).

**Figure 2.**
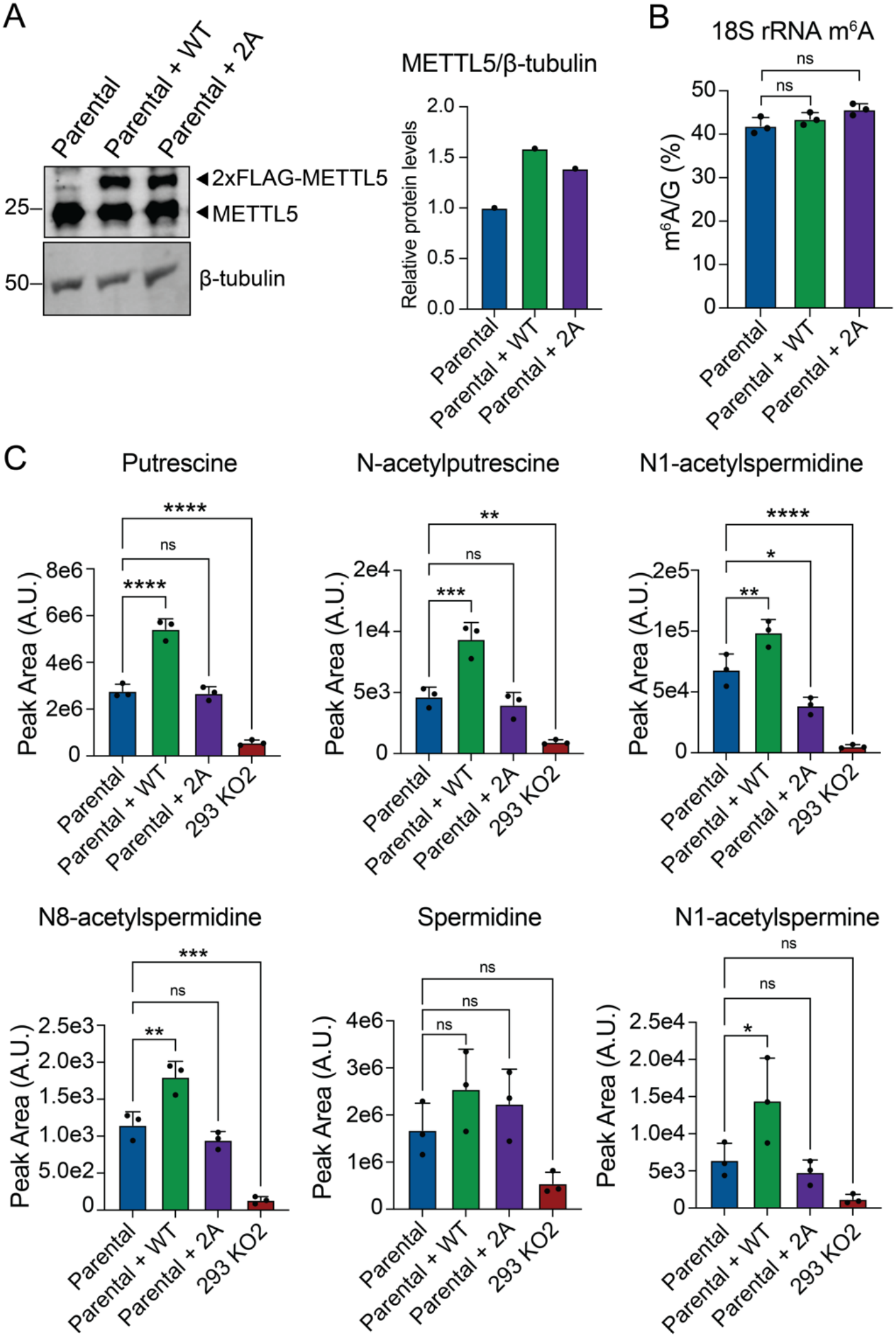
Polyamine levels increase with METTL5 overexpression. (A) Western blot analysis of METTL5 protein expression in 293 Parental cells, and 293 parental cells with stable expression 2xFLAG-METTL5 WT or 2xFLAG-METTL5 2A. Right, western blot quantification of the ratio of METTL5 to β-tubulin (loading control) signal intensity. (B) LC-MS/MS of m^6^A levels normalized to guanosine of a 40mer RNA fragment surrounding the 18S m^6^A site isolated from 293 Parental, Parental + WT, or Parental + 2A cells. Analyzed by one-way ANOVA with Dunnett’s multiple comparisons test, comparing each to Parental (*n* = 3). (C) Putrescine, N-acetylputrescine, N1-acetylspermidine, N8-acetylspermidine, spermidine, and N1-acetylspermine levels in Parental and METTL5 overexpression cell lines. Total metabolite pool sizes are shown. Analyzed determined by one-way ANOVA with Dunnett’s multiple comparisons test, comparing each to Parental (*n* = 3). Bars show mean ± s.d. ****p < 0.0001, ***p < 0.001, **p < 0.01, *p < 0.05; ns, not significant.

Similarly, METTL5 overexpression did not induce elevated m^6^A methylation on polyA-enriched RNA, suggesting that this moderate level of METTL5 overexpression is not sufficient to broadly induce methylation on mRNAs (Supp. Fig. 2A). Despite this lack of additional 18S rRNA m^6^A methylation, we did observe increased levels of putrescine, N-acetylputrescine, N1-acetylspermidine, N8-acetylspermidine, and N1-acetylspermine in METTL5 WT overexpression cells, but not in METTL5 2A overexpression cells (Fig. 2C, Supp. Fig 2B, Supp. Table 2). Taken together, this suggests that the abundance of these specific polyamines is tuned by METTL5 catalytic activity in a bidirectional manner that is not through altered stoichiometry of 18S rRNA m^6^A methylation.

### METTL5 KO induces cell line-specific effects on gene expression

To determine the molecular mechanism that links METTL5 activity to the changes in polyamines that we observe, we performed extensive gene expression profiling on our panel of METTL5 cell lines at both the RNA and protein levels. Previous studies have suggested that METTL5 influences global levels of translation [11,12,26,35], while others have found only limited or transcript-specific effects on translation [13,15,16,36], leaving this question unresolved. However, these studies were performed across different model organisms and cell lines, leaving open the possibility that cell type-specific effects and other environmental factors influenced the outcomes of these experiments.

We performed RNA-seq analysis of 293 KO2 + WT and METTL5 KO2 cells, HeLa WT and KO cells, and U87 WT and KO cells, and observed a wide range of differentially expressed transcripts in each cell line (Fig. 3A, Supp. Table 3). Gene ontology analysis revealed some functional themes across all three cell lines, including cell adhesion, extracellular matrix, and cell motility-related annotations (Fig. 3B), all of which could have cell-type specific effects on cell proliferation as has been observed in earlier METTL5 studies [9,12,13,27,30,31]. Indeed, cell proliferation and clonogenicity were slightly reduced in HeLa METTL5 KO cells, but not in 293 or U87 METTL5 KO cells (Supp. Fig. 3A,B). In light of the polyamine phenotype observed in our METTL5 KO cells, one differentially expressed gene that stood out was spermidine/spermine N1-acetyltransferase 1 (*SAT1*), a catabolic enzyme that breaks down the polyamines, which we find downregulated in METTL5 KO cells (Fig 1E, Supp. Table 3).

**Figure 3.**
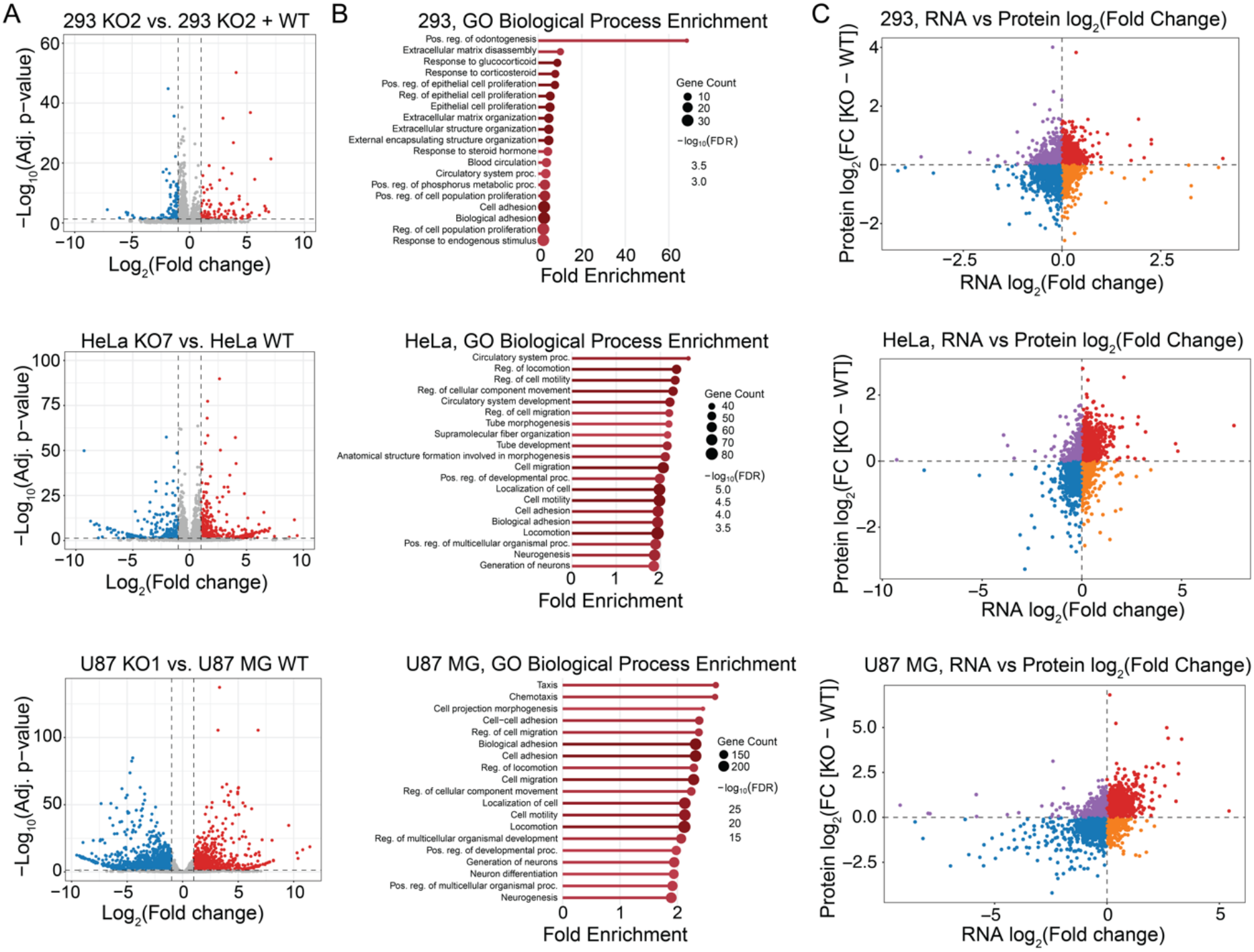
Gene expression profiles vary between WT and KO 293, U87, and HeLa cells. (A) Volcano plot showing differentially expressed genes in 293 KO2 + WT vs KO2 cells (top), HeLa WT vs KO (middle), and U87 WT vs KO1 (bottom). Dashed lines at adjusted p-value <0.05 and log2FC at 1.0 were set as the threshold for differentially expressed genes. (B) Gene Ontology Biological Process enrichment of differentially expressed genes in 293 KO2 + WT or KO2 cells (top), HeLa WT vs KO7 (middle), and U87 WT or KO1 (bottom). (C) Effects of METTL5 KO on RNA and protein expression as displayed by log2(Fold Change) of RNA expression versus log2(Fold Change) of protein expression in KO cells relative to KO2 + WT (293s) or WT (HeLa or U87 cells). Red points are increased at both the RNA and protein level (log2FC > 0 in both datasets), blue points are decreased at both levels (log2FC < 0 in both), purple points are increased at the protein level but decreased at the RNA level, and orange points are decreased at the protein level but increased at the RNA level. Dashed lines indicate log2FC = 0.

Previous studies have suggested transcript-specific effects of METTL5 on translation, so we considered the possibility that polyamine-regulatory factors may be regulated at the protein level. We performed label-free whole cell proteomics on METTL5 KO and WT lines using data independent acquisition methods to directly capture gene-specific, METTL5-dependent changes in protein expression. Within each background (293, HeLa, and U87) we found relatively small changes in the levels of specific proteins and little consistency across cell lines (Supp. Table 4). Among proteins known to be linked to polyamines that were detectable in the proteomics data, none were consistently differentially expressed in METTL5 KO cells relative to their WT counterparts.

For key enzymes involved in polyamine synthesis that were not detectable by proteomics and for which specific antibodies were commercially available, we directly measured their expression by western blotting. We observed no significant expression changes in ornithine decarboxylase 1 (ODC1), spermidine synthase (SRM), adenosylmethionine decarboxylase 1 (AMD1), spermine oxidase (SMOX), peroxisomal N1-acetylspermine/spermidine oxidase (PAOX), or spermine synthase (SMS) between 293 KO2 + WT or KO2 cells (Supp. Fig. 3C).

Lastly, polyamines have previously been linked to translational regulation via eIF5A, a translation factor that carries the unique modification hypusine. Hypusine is derived from the polyamine spermidine, so we measured the levels of total and hypusinated eIF5A by western blot to determine whether the reduced spermidine levels in METTL5 KO cells alter eIF5A hypusination. In all three cell lines, both total and hypusinated eIF5A levels did not change significantly in METTL5 KO cells relative to their wild type counterparts (Supp. Fig. 3D).

We further integrated the RNA-seq and proteomics data from each cell line pair to identify genes that could be regulated post-transcriptionally, possibly at the level of protein translation in a METTL5-dependent manner (Fig. 3C). While the analysis of each cell line pair revealed genes that may be specifically up- or down-regulated at the protein but not the RNA level, these results were cell line specific and could not account for METTL5-dependent changes in polyamine levels. Taken together, though we measured protein levels directly which captures the overall impact of both translational and post-translational regulatory mechanisms, our data are consistent with the variable effects of METTL5 on protein translation across different cell lines observed in previous studies.

### METTL5 KO alters levels of reactive oxygen species in a cell-type specific manner

Beyond putative roles in translation, multiple studies have also linked METTL5 to oxidative stress responses and cell death pathways [15,27–31,44]. Specifically, METTL5 has repeatedly been linked to altered susceptibility to ferroptosis, an iron-dependent cell death pathway driven by peroxidation of lipids in cellular membranes [48]. Though the mechanisms proposed in each study vary, the majority suggest that METTL5 KO results in higher sensitivity to compounds that induce ferroptosis [27–29,31]. Polyamines have similarly been linked to ferroptosis [49,50], so we hypothesized METTL5-dependent changes in ferroptosis may be caused by METTL5-mediated changes in polyamine levels.

To explore the role of ferroptosis in our METTL5 KO cell lines, we first measured the levels of glutathione peroxidase 4 (GPX4), an antioxidant enzyme that mitigates toxic lipid peroxides, and solute carrier family 7 member 11 (SLC7A11), a critical component of a heterodimeric complex that imports cystine, a key precursor in glutathione synthesis. Expression of both GPX4 and SLC7A11 are induced in ferroptosis and are downregulated in some METTL5 KO models [31,33,40,44], though the mechanisms proposed and the functional consequences for cell growth vary substantially across experiments. Notably, in 293 METTL5 KO cells we saw no change in the expression of either GPX4 or SLC7A11 (Fig. 4A), while SLC7A11 was upregulated in the U87 METTL5 KO cells (but not GPX4; Fig. 4B). These results were also corroborated by our whole cell proteomics analysis (Supp. Table 4). Consistent with SLC7A11 upregulation, colony formation assays demonstrate that U87 METTL5 KO cells are more resistant to the ferroptosis inducer erastin than U87 WT cells (Fig. 4C). However, lipid peroxidation levels measured by flow cytometry analysis with BODIPY C11 581/591 stain suggest no significant changes between U87 WT and METTL5 KO cell lines, with or without erastin treatment (Fig. 4D). Moreover, supplementation with spermidine did not exacerbate or mitigate the effect on lipid peroxidation, suggesting that polyamines do not directly mediate or modulate METTL5-dependent effects on ferroptosis in U87 cells.

**Figure 4.**
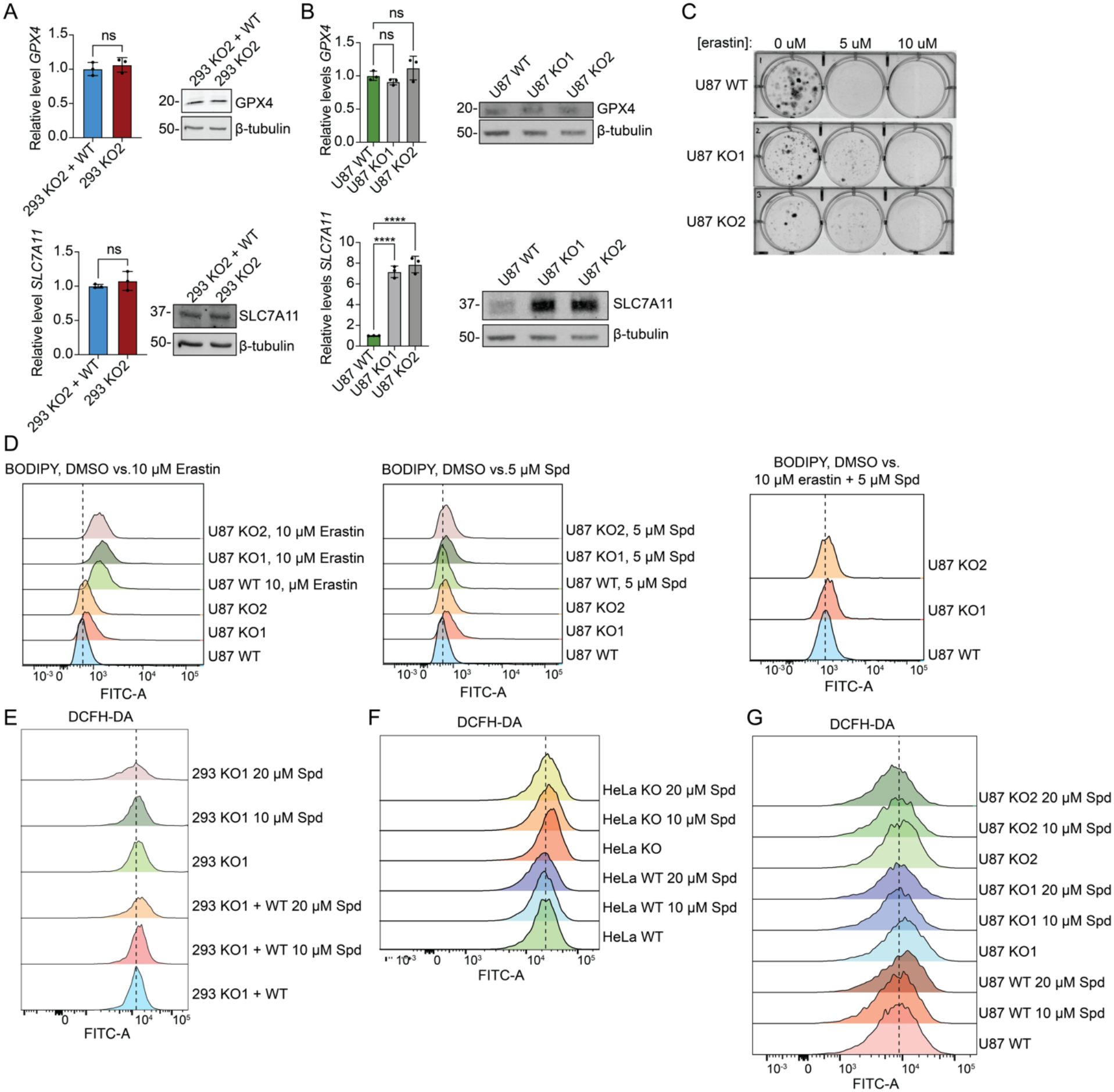
Investigation of polyamines and METTL5 physiology. (A) Left, *GPX4* and *SLC7A11* mRNA fold change in 293 KO2 + WT or KO2 cells using *HPRT1* as an internal control. Right, western blot analysis of GPX4 and SLC7A11 protein expression in 293 KO2 + WT or KO2 cells using β-tubulin as a loading control. Analyzed by unpaired two-tailed t-test for each gene (*n* = 3). (B) Left, *GPX4* or *SLC7A11* mRNA fold change in U87 WT or KO cells using *HPRT1* as an internal control. Right, western blot analysis of GPX4 or SLC7A11 protein expression in U87 WT or KO cells using β-tubulin as a loading control. Analyzed by unpaired two-tailed t-test (*n* = 3). (C) Colony formation assays for U87 WT or KO cells treated with DMSO, 5 μM or 10 μM erastin for 14 days. (D) Flow cytometry to detect lipid peroxidation with BODIPY 581/591 C11 stain. (Left) U87 WT or KO cells treated with DMSO or 10 μM erastin for 24 h. (Middle) U87 WT or KO cells treated with 5 μM spermidine for 24 h. (Right) U87 WT or KO cells treated with 10 μM erastin and 5 μM spermidine for 24 h. (E-G) Flow cytometry to detect ROS with DCFH-DA stain. (E) 293 KO1 + WT or KO1 cells treated with 10 μM or 20 μM spermidine for 24 h. (F) HeLa WT or KO cells treated with 10 μM or 20 μM spermidine for 24 h. (G) U87 WT or KO cells treated with 10 μM or 20 μM spermidine for 24 h. Bars show mean ± s.d. ****p < 0.0001, ***p < 0.001, **p < 0.01, *p < 0.05; ns, not significant.

The cell line-specific effects of METTL5 KO on ferroptosis that we observe are consistent with the current literature, including reports of different functional effects of METTL5 loss on ferroptosis and cell death [27–29,31]. In light of additional studies linking METTL5 to oxidative stress responses more generally, we wondered whether the effects on ferroptosis were merely one consequence of broader changes in reactive oxygen species (ROS) in METTL5 KO models. Polyamines have been reported to have antioxidant properties [51,52]; thus changing their levels, as occurs in METTL5 KO or overexpression, could modulate the accumulation and response to ROS. To capture a broad swath of ROS types, we stained cells with 2′,7′-dichlorodihydrofluorescein diacetate (DCFH-DA), a cell-permeable dye that fluoresces upon oxidation [53]. We again observed cell-type specific differences: METTL5 KO in 293 cells had minimal effects on ROS levels (Fig. 4E), while both HeLa and U87 cells showed evidence of elevated ROS levels in METTL5 KO relative to WT cells (Fig. 4F,G). Supplementation with the polyamine spermidine had minimal effects on 293 cells (Fig. 4E), while it restored ROS levels in HeLa and U87 METTL5 KO cells to basal levels (Fig. 4F,G). This could be the result of the different basal levels of polyamines in different cell lines: while polyamines have been reported to have antioxidant properties, elevated polyamine levels can paradoxically increase cellular ROS levels because their catabolism can produce hydrogen peroxide [54].

Taken together, these measurements of both lipid peroxidation specifically and ROS more generally in METTL5 KO cells highlights a critical issue that has also emerged in the literature, which is that the downstream effects of METTL5 KO on stress response and cell death pathways varies depending on the cell lines used [26,37]. This is perhaps not surprising given that stress signaling pathways integrate multiple signals and can be heavily influenced by the gene expression and metabolic profile of each cell line [55]. This may also underlie the cell line-specific effects of METTL5 KO on cell proliferation that we and others have observed (Supp. Fig. 3A,B). In light of these results, we suggest that while METTL5 influences cellular processes that are linked to stress response pathways, it may not be doing so directly and instead regulates a yet to be identified pathway that impinges on all of these pathways.

### SAT1 expression responds to altered METTL5 activity

While our unbiased analyses of METTL5-induced changes are consistent with previous studies, this left the question of how METTL5 levels regulate polyamine levels unanswered. We therefore took a more targeted approach by measuring the levels of factors known to be involved in polyamine metabolism in METTL5 WT and KO cells. While we observed no significant differences in the expression of *OAZ*, *ODC*, *PAOX*, *SMOX*, or *SMS* at the RNA or protein levels, *SAT1*, a polyamine catabolic enzyme, was downregulated to varying degrees in the 293, U87, and HeLa METTL5 KO cells (Supp. Fig. 3C, Supp. Table 3). RT-qPCR analysis of *SAT1* confirmed these results (Fig. 5A-C). Moreover, *SAT1* mRNA expression was rescued by the addition of 2xFLAG-METTL5 WT, but not by catalytically dead 2A mutant in 293 METTL5 KO cells, suggesting that this effect is m^6^A modification-dependent (Fig. 5A). Because cellular SAT1 protein levels are very low (and undetectable in our proteomics data), we relied on supplementation with the polyamine analog DENSPM to stabilize SAT1 protein sufficiently for detection by western blot. While SAT1 protein was nearly undetectable in 293, U87 and HeLa cells, we detected reduced SAT1 levels in all METTL5 KO cells upon DENSPM addition (Fig. 5D-F). In 293 METTL5 KO cells, SAT1 levels were restored by rescue with 2xFLAG-METTL5 WT, but not by 2X-FLAG-METTL5 2A (Fig. 5D).

**Figure 5.**
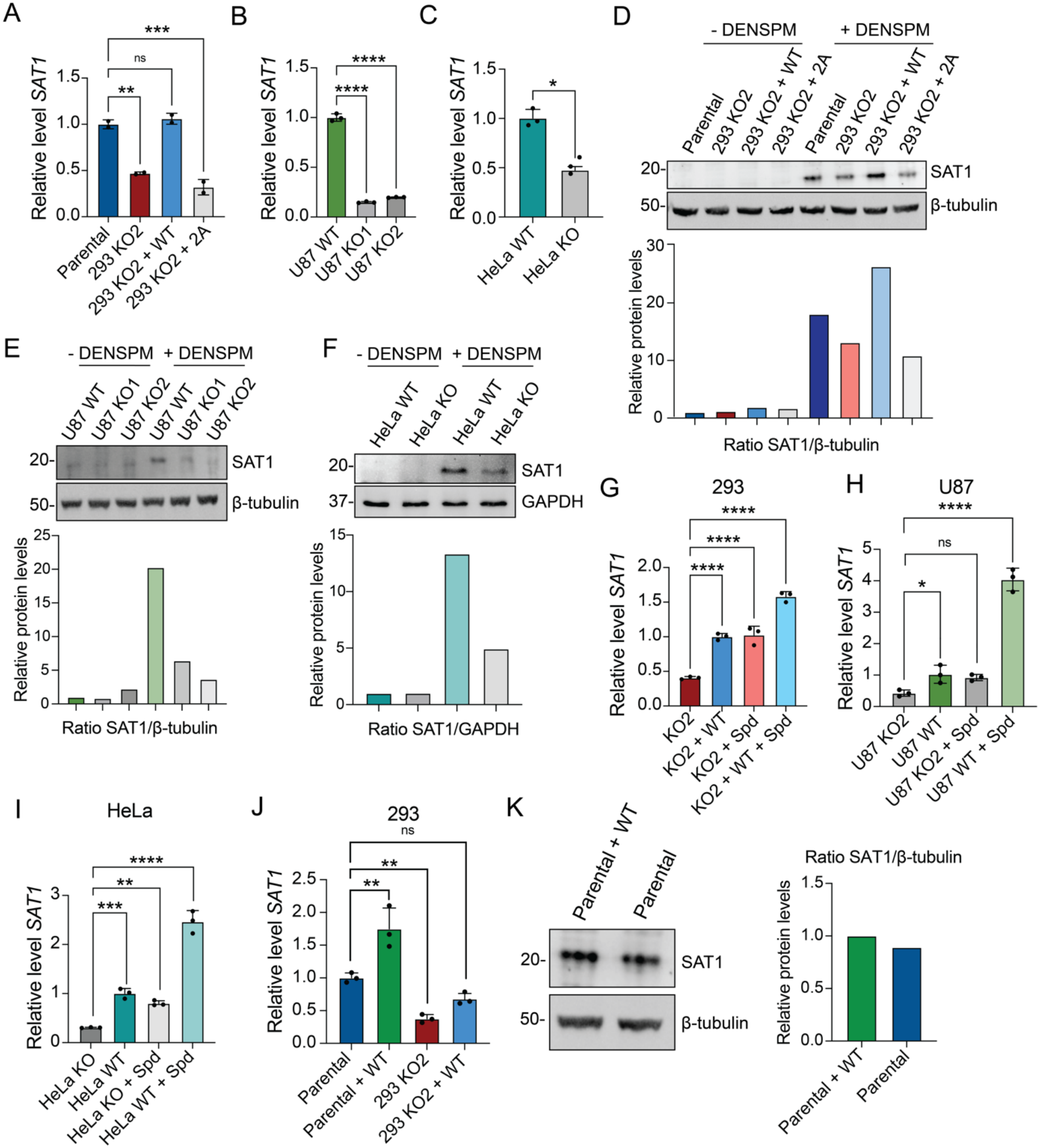
*SAT1* mRNA and protein decreases with METTL5 depletion. (A) *SAT1* mRNA fold change in 293 Parental, KO2 + WT, KO2, or KO2 + 2A cells using *HPRT1* as an internal control. Analyzed by one-way ANOVA with Dunnett’s multiple comparisons test, comparing each to Parental (*n* = 3). (B) *SAT1* mRNA fold change in U87 WT or KO cells using *HPRT1* as an internal control. Analyzed by one-way ANOVA with Dunnett’s multiple comparisons test, comparing each to U87 WT (*n* = 3). (C) *SAT1* mRNA fold change in HeLa WT or KO cells using *HPRT1* as an internal control. Analyzed by unpaired two-tailed t-test (*n* = 3). (D) Western blot analysis of SAT1 protein expression in 293 Parental, KO2 + WT, KO2, or KO2 + 2A cells treated with 10 μM DENSPM for 24 h to detect SAT1 expression. β-tubulin serves as a loading control. (Bottom) Western blot quantification of the ratio of SAT1 to β-tubulin signal intensity. (E) Western blot analysis of SAT1 protein expression in U87 WT or KO cells treated with 10 μM DENSPM for 24 h to detect SAT1 expression. β-tubulin serves as a loading control. (Bottom) Western blot quantification of the ratio of SAT1 to β-tubulin signal intensity. (F) Western blot analysis of SAT1 protein expression in HeLa WT or KO cells treated with 20 μM DENSPM for 24 h to detect SAT1 expression. β-tubulin serves as a loading control. (Bottom) Western blot quantification of the ratio of SAT1 to β-tubulin signal intensity. (G) *SAT1* mRNA fold change in 293 KO2 + WT or KO2 cells treated with 50 μM spermidine for 24 h using *HPRT1* as an internal control. Analyzed by one-way ANOVA with Dunnett’s multiple comparisons test, comparing each to 293 KO2 (*n* = 3). (H) *SAT1* mRNA fold change in U87 WT or KO2 cells treated with 50 μM spermidine for 24 h using *HPRT1* as an internal control. Analyzed by one-way ANOVA with Dunnett’s multiple comparisons test, comparing each to U87 KO2 (*n* = 3). (I) *SAT1* mRNA fold change in HeLa WT or KO cells treated with 100 μM spermidine for 24 h using *ACTB* as an internal control. Analyzed by one-way ANOVA with Dunnett’s multiple comparisons test, comparing each to HeLa KO (*n* = 3). (J) *SAT1* mRNA fold change in 293 Parental, Parental + WT, KO2 + WT, or KO2 cells using *HPRT1* as an internal control. Analyzed by one-way ANOVA with Dunnett’s multiple comparisons test, comparing each to Parental (*n* = 3). (K) Western blot analysis of SAT1 protein expression in 293 Parental + WT or Parental cells treated with 10 μM DENSPM for 24 h. β-tubulin serves as a loading control. (Right) Western blot quantification of the ratio of SAT1 to β-tubulin signal intensity. Bars show mean ± s.d. ****p < 0.0001, ***p < 0.001, **p < 0.01, *p < 0.05; ns, not significant.

SAT1 catalyzes the rate limiting step in polyamine catabolism (Fig 1E) and is downregulated response to low-polyamine conditions to prevent further breakdown of spermine and spermidine [56,57]. Conversely, elevated levels of polyamines can induce SAT1. We thus hypothesized that SAT1 was not itself directly regulated by METTL5, but that its levels were responding to the changing polyamine levels upon METTL5 loss. Indeed, supplementation with spermidine directly in the cell growth media elevated *SAT1* mRNA expression in both METTL5 WT and KO cells in all three backgrounds (293, HeLa, and U87; Fig. 5G-I). Both the basal and spermidine-treated levels of SAT1 were lower in METTL5 KO cells relative to their respective WT counterparts, possibly reflecting the lower baseline polyamine levels in METTL5 KO cells. Similarly, *SAT1* mRNA expression paralleled METTL5 activity in the parental 293 Flp-In cells with additional 2xFLAG-METTL5 WT, though there was no detectable effect on SAT1 protein levels is (Fig. 5J,K). Taken together, these data suggest that the ability of cells with reduced or elevated METTL5 levels sense changes in polyamine levels and induce the appropriate transcriptional response, and that METTL5 influences polyamine metabolism by a different mechanism, upstream of *SAT1*-mediated control mechanisms.

### METTL5 expression responds to changes in cellular methionine and SAM levels

In light of the fact that polyamine biosynthetic enzymes remain unchanged and that downstream catabolic processes via *SAT1* appear to operate normally, we shifted our focus further upstream from polyamine metabolism. In particular, we noted that the polyamines that consistently responded to changing METTL5 activity were found within a cluster with direct links to methionine metabolism via consumption of decarboxylated SAM (dcSAM; Fig. 6A). SAM is also the methyl donor in METTL5-mediated m^6^A methylation, so we speculated that there might be a link between METTL5-mediated consumption of SAM for RNA methylation and dcSAM consumption for polyamine biosynthesis. Specifically, we hypothesized that reduced METTL5-mediated m^6^A methylation could serve as a signal of depleted SAM, which could in turn inhibit polyamine biosynthesis to mitigate further SAM consumption. While SAM and methionine levels were not significantly altered in METTL5 KO cells (Supp. Fig. 4A), the lack of METTL5 catalytic activity in METTL5 KO or METTL5 KO + 2A cells could “trick” cells into sensing a SAM-depleted state, perhaps due to lack of 18S rRNA m^6^A methylation.

**Figure 6.**
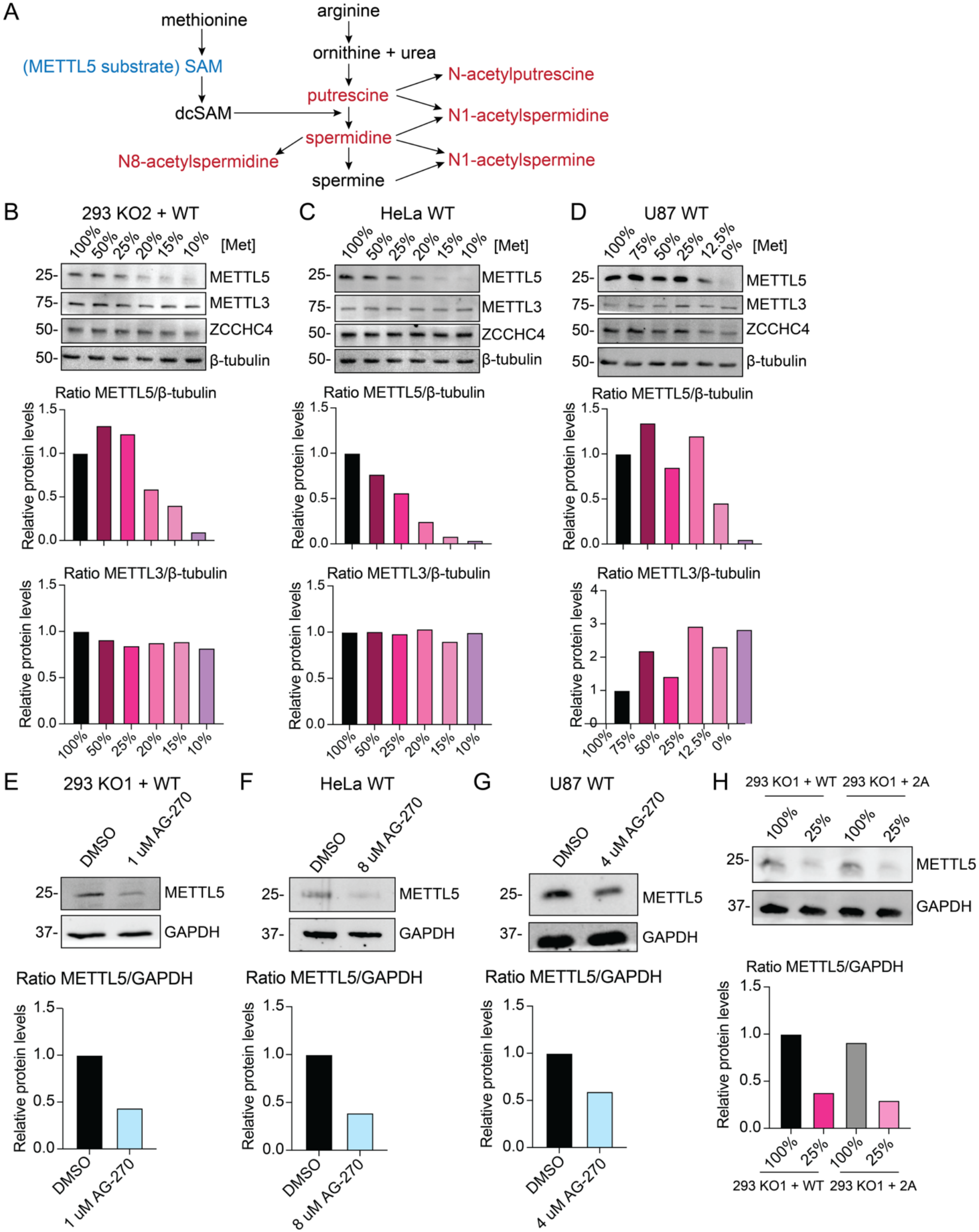
METTL5 responds to SAM levels. (A) Schematic of polyamine pathway highlighting that SAM, the METTL5 substrate, is also a a precursor for polyamine biosynthesis. Highlighted in red are polyamines that were reduced in METTL5 KO cells. (B,C) Western blot analysis of METTL5, METTL3, and ZCCHC4 protein expression in 293 KO2 + WT cells (B) and HeLa WT (C) grown in 100%, 50%, 25%, 20%, 15%, or 10% methionine media for 48 h. β-tubulin serves as a loading control. (Bottom) Western blot quantification of the ratio of METTL5 or METTL3 to β-tubulin signal intensity. (D) Western blot analysis of METTL5, METTL3, and ZCCHC4 protein expression in U87 WT cells grown in 100%, 75%, 50%, 25%, 12.5%, or 0% methionine media for 48 h. β-tubulin serves as a loading control. (Bottom) Western blot quantification of the ratio of METTL5 or METTL3 to β-tubulin signal intensity. (E) Western blot analysis of METTL5 protein expression in 293 KO1 + WT cells treated with 1 μM AG-270 for 72 h. GAPDH serves as a loading control. (Bottom) Western blot quantification of the ratio of METTL5 to GAPDH signal intensity. (F) Western blot analysis of METTL5 protein expression in HeLa WT cells treated with 8 μM AG-270 for 48 h. GAPDH serves as a loading control. (Bottom) Western blot quantification of the ratio of METTL5 to GAPDH signal intensity. (G) Western blot analysis of METTL5 protein expression in U87 WT cells treated with 4 μM AG-270 for 48 h. GAPDH serves as a loading control. (Bottom) Western blot quantification of the ratio of METTL5 to GAPDH signal intensity. (H) Western blot analysis of METTL5 protein expression in 293 KO1 + WT or KO1 + 2A cells treated with 100% or 25% methionine media for 48 h. GAPDH serves as a loading control. (Bottom) Western blot quantification of the ratio of METTL5 to GAPDH signal intensity.

To test this possibility, we measured METTL5 expression in cells grown in methionine depleted media. Using standard growth media with dialyzed fetal bovine serum as a starting point (including ∼30 mg/L, or 200 uM, methionine), we reduced methionine levels to 50%, 25%, 20%, 15%, and 10% of the original growth media and measured METTL5 protein expression after 48 hours. Methionine adenosyltransferase 2A (*MAT2A*), which catalyzes the production of SAM and is upregulated to activate SAM biosynthesis, served as a marker of effective methionine depletion (Supp. Fig. 4B). As predicted by our model, methionine depletion reduced METTL5 protein levels in a dose-dependent manner in 293, HeLa, and U87 cells, while the levels of other m^6^A methyltransferases such as METTL3 (mRNA [58]) and ZCCHC4 (28S rRNA [59,60]) remained stable (Fig. 6B-D, Supp. Fig. 4C). The effect on the obligate stabilizing METTL5 binding partner, TRMT112, varied across different cell lines; TRMT112 levels sometimes also decreased in response to methionine depletion, but not consistently (Supp. Fig. 4D). This effect was not reflected at the mRNA level, with levels of both *METTL5* and *TRMT112* mRNA increasing slightly (Supp. Fig. 4E). To ensure that this was due specifically due to lack of methionine and not other differences in culture media composition, we added methionine back to 0% methionine growth media and validated METTL5 expression rescue (Supp. Fig. 4F). Inhibition of MAT2A directly via the small molecule inhibitors AG-270 [61] or PF-9366 [62] had the same effect, reducing METTL5 protein levels (Fig. 6E-G, Supp. Fig. 4G,H). Methionine depletion also reduced levels of 2xFLAG-METTL5 2A, which is predicted to still bind SAM despite methyltransferase activity being disrupted (Fig. 6H) [9]. These data suggest a model in which METTL5 levels decrease under SAM depleted conditions, serving as a signal to regulate downstream responses including polyamine metabolism. Cells that lack METTL5 expression or activity have broken this regulatory chain, causing METTL5 loss of function cells to respond as though SAM is depleted, even under SAM replete conditions.

Given that METTL5 regulates 18S rRNA m^6^A methylation, we turned to LC-MS/MS to determine how methionine depletion and the concomitant loss of METTL5 expression impact 18S rRNA methylation. Surprisingly, we found that 18S rRNA m^6^A levels remained stable after 48 hours of methionine depletion (Supp. Fig. 4I). Ribosomal RNAs are very abundant and quite stable, so one interpretation of these data is that the 48 hour depletion time is not sufficient to allow for sufficient rRNA turnover to detect a drop in 18S rRNA m^6^A methylation. However, even under conditions where 18S rRNA methylation has not yet changed at the bulk level, we did observe changes in *SAT1* mRNA expression suggesting that polyamine metabolism is responding to this depletion in the absence of significant loss of rRNA methylation (Supp. Fig. 4J). Though it has been proposed that no additional METTL5 substrates exist, these data do leave open the possibility that METTL5 activity is not restricted to 18S rRNA. This possibility is further supported by the fact that the increased polyamine levels we observe upon METTL5 overexpression do not induce a concomitant increase in 18S rRNA m^6^A levels (Fig. 2B).

All together, our data suggest that METTL5 serves as a sensor for methionine metabolic flux, and that disrupting its activity induces cells to respond as if SAM levels are depleted. Polyamine biosynthesis requires SAM via consumption of dcSAM in the conversion of putrescine to spermidine, and spermidine to spermine (Fig. 1E), and so under SAM depleted conditions, flux through this metabolic pathway is reduced to prevent further SAM depletion. While this activity depends on METTL5 catalytic activity, our data cannot exclude the possibility that this sensing mechanism may not occur through 18S rRNA m^6^A methylation.

## Discussion

While METTL5 has highly conserved m^6^A methyltransferase activity on 18S rRNA in multicellular organisms, the function of this methyltransferase and the 18S rRNA m^6^A site remain unclear. METTL5 KO studies have been performed across multiple model organisms and cell lines, and yet the consequences of METTL5 loss on translation and downstream cellular processes such as ferroptosis vary by study [9,10,12,13,15,16,26,31,35–37,41,44]. Moreover, different molecular mechanisms underlying METTL5-mediated changes are proposed in all of these systems, and a cohesive model for the physiological function of METTL5 remains elusive [63]. Thus, while misregulated METTL5 can have negative implications for human health, it remains unclear what lies at the root of these problems at the molecular level.

Due to the ubiquitous influence that cellular metabolism has on all cellular processes, we performed an unbiased metabolomics screen to identify specific metabolites and pathways misregulated in multiple METTL5 KO cell lines. Through this screen, we identified an unanticipated link between METTL5 and polyamines, small organic cations with wide ranging roles in cell growth, gene expression, and stress response signaling pathways [45,46,51]. Specifically, we found that the polyamines putrescine, spermidine, N-acetylputrescine, and N1-acetylspermidine are regulated bidirectionally by METTL5: loss of METTL5 expression or activity decreases polyamine levels, while elevated METTL5 expression increases them. (Fig. 1,2). While many METTL5-associated phenotypes vary substantially by cell line, we observe this polyamine phenotype across three divergent cell lines in METTL5 KO clones. Though we tested the effects of METTL5 KO on gene expression, ferroptosis and ROS levels, we found no consistent METTL5-dependent differences that could explain the link between METTL5 and polyamines or more broadly reveal the physiological function of METTL5 (Fig. 3,4). Given that the downstream cellular response to METTL5-dependent polyamine changes appeared intact (Fig. 5), we turned our attention further upstream. Methionine metabolism is intimately linked to both polyamine biosynthesis (Fig. 1,6) and METTL5 function, which relies on SAM as the methyl donor for its m^6^A methyltransferase activity. Depleting methionine from growth media or inhibiting MAT2A, a key SAM biosynthetic enzyme, reduced METTL5 expression levels in all tested cell lines. This sets up a new model for METTL5 function, which is that it serves as a sensor for methionine metabolic status in cells and modulates downstream polyamine biosynthesis to mitigate further consumption of methionine metabolites (Fig. 6).

This unexpected link between METTL5 and methionine metabolism is reminiscent of METTL16, another m^6^A methyltransferase linked to this metabolic pathway. Under SAM replete conditions, METTL16 m^6^A-methylates *MAT2A* mRNA, but under SAM depleted conditions, METTL16 remains bound to *MAT2A* with a longer residence time, inducing splicing of a retained intron and thereby facilitating MAT2A expression to activate SAM synthesis [64]. However in this case, METTL5 does not directly regulate methionine metabolism, as neither methionine nor SAM levels change significantly in METTL5 KO cells. Instead, METTL5 seems to function as a sensor that modulates downstream responses like polyamine synthesis, which consumes SAM, but possibly other unidentified pathways as well.

In addition to SAM, methionine is also a critical precursor for synthesis of taurine and glutathione, compounds that are critical for maintaining cellular redox homeostasis [65–67]. This is particularly intriguing in light of observations here and in recent METTL5 studies suggesting that METTL5 KO alters cellular susceptibility and activation of stress response pathways such as ferroptosis. It is possible that our newly identified function for METTL5 as a sensor for methionine metabolic status could figure into all of these findings, and that the varied responses across cell lines are caused by the interaction between their different gene expression and metabolic profiles. METTL5-mediated cellular changes may therefore indeed be cell type specific, depending on how flux through specific metabolic pathways, activity of specific signaling pathways, and other factors intersect with METTL5-mediated sensing of methionine metabolism and downstream effects on polyamines. The additional, wide ranging roles of polyamines in cell proliferation and gene expression regulation further complicate this picture.

Given the activity of METTL5 on 18S rRNA, translational regulation of polyamine biosynthesis factors initially appeared to be a straightforward link between METTL5 and the changes in polyamine levels we observed. However, despite our best efforts, we did not see evidence of altered levels of polyamine biosynthesis enzymes. We also did not see evidence for altered polyamine import or export, as the levels of polyamines in supernatant media followed the same trends as the cellular polyamine measurements. Thus the mechanism by which METTL5 modulates polyamines remains to be disentangled in future work. Notably, while it has been argued that 18S rRNA is the only target for METTL5 activity [68], our data cannot exclude that METTL5-mediated regulation of polyamines may occur through another target or activity. Specifically, when methionine or SAM are depleted and METTL5 levels drop, we do not observe a concomitant drop in 18S rRNA m^6^A levels even while transcriptional responses suggest that cells detect the methionine/SAM depletion. Interestingly, at this point, SAT1 mRNA levels are elevated, which has been observed in stress responses in other contexts [49]. It is possible that rRNA has not turned over sufficiently for new, non-m^6^A-methylated 18S rRNA to accumulate and that translational changes associated with this newly-synthesized 18S rRNA are involved in modulating polyamine biosynthesis. But these data, combined with our observation that polyamine levels increase with elevated METTL5 expression even in the absence of elevated 18S rRNA m^6^A levels, suggest that we should consider the possibility that METTL5 has additional functions.

Taken together, in this work we have identified a novel, bidirectional function for METTL5 in regulating polyamine levels in response to methionine metabolic status in cells. However the molecular mechanism remains unclear and many new questions arise about the role of this regulatory axis more broadly. How does METTL5 expression decrease in response to methionine depletion, and does this vary by tissue type? Previous studies have largely, though not exclusively, been performed in cell culture under methionine replete conditions, but the fact that methionine and SAM levels can regulate METTL5 protein levels suggest that tissue-specific differences in metabolite levels could modulate METTL5 expression and, in turn, 18S rRNA m^6^A stoichiometry. The notion that 18S rRNA may not be fully methylated in all contexts remains to be further explored but has critical implications for our understanding of METTL5-associated phenotypes. Furthermore, how such changes might influence METTL5-mediated changes in translation remains to be explored in more detail. While METTL5 KO studies suggest that 18S rRNA is the only substrate of METTL5 activity [9,68], it remains possible that altered expression or subcellular distribution of METTL5 in disease could induce methylation of additional targets. Lastly, while our data suggest that the levels of the obligate METTL5 binding partner, TRMT112, do not consistently change upon methionine depletion, the role of TRMT112 in the METTL5-polyamine regulatory axis may not be limited to its interaction with METTL5.

TRMT112 has multiple additional binding partners, including other rRNA methyltransferases [69–71]. Depletion of METTL5 could release more TRMT112 for interactions with other binding partners, adding further complexity to this system. Taken together, our work has revealed new links between METTL5 and metabolism that have critical implications for how loss- and gain-of-function phenotypes are interpreted.

## Methods

### Cell culture

HEK-293 Flp-In cells (293) were purchased from Thermo Fisher Scientific, HeLa and U87 MG (U87) cells were purchased from ATCC. Cells were maintained at 37°C and 5% CO_2_ in Dulbecco’s Modified Eagle Medium (DMEM) supplemented with 10% FBS (Gibco), 1% pen/strep (Gibco), and 1 mM sodium pyruvate (Gibco). For methionine depletion, cells were cultured in DMEM lacking methionine, glutamine, and cystine (Gibco), supplemented with 10% dialyzed FBS, and 1 mM sodium pyruvate (0% methionine). Complete DMEM containing 30 mg/L methionine served as the 100% methionine condition. Intermediate concentrations were prepared by mixing the 0% and 100% methionine at the indicated ratios. Cells were grown for 48 h. For MAT2A inhibition, 293 cells were treated with DMSO or 1 µM AG-270 (MedChemExpress, HY-138630) for 48 h. U87 cells were treated with DMSO or 4 µM AG-270 for 72 h and HeLa cells were treated with DMSO or 8 µM AG-270 for 48 h.

### Construction and validation of KO cell lines

293 and U87 METTL5-KO cells were generated using CRISPR-Cas9 and guide RNAs targeting exons 2 and 3 of METTL5. HeLa KO cells used were previously established [13]. Guide RNAs were cloned into pX459 (Addgene, 62988 [72]) by first phosphorylating 100 pmol of each guide and its reverse complement with T4 PNK for 30 min at 37°C, then annealing at 95°C for 5 min followed by a ramp down to 25°C at 5°C per minute. The annealed guides were ligated into pX459 digested with BbsI using T4 DNA ligase and the resulting construct was transformed into NEB 10-beta competent cells. All plasmids were sequence-verified. 293 and U87 cells were transfected with 2 guide RNA constructs, pX459/METTL5-guide2 and pX459/METTL5-guide3, to delete regions in exons 2-3 using Lipofectamine 3000 according to manufacturer protocol. 48 h later, cells were selected with 1 µg/mL puromycin for approximately one week. Cells were diluted to 1 cell/mL and 100 μL was plated in each well of a 96-well plate. Single cells were grown up and expanded for 3 weeks, followed by protein, RNA, and DNA collection for all cell lines. METTL5 KO was validated by western blot and genomic DNA PCR.

### DNA constructs

To clone 2xFLAG-METTL5 into the pcDNA5/FRT vector, the METTL5 sequence was PCR-amplified with F and R primers introducing XhoI and HindIII restriction sites. The pcDNA5/FRT vector and METTL5 PCR product was digested with XhoI and HindIII. Following digestion, the pcDNA5/FRT vector was gel extracted and then ligated with the digested insert using T4 DNA ligase. The resulting construct was transformed into NEB 10-beta competent cells and grown on carbenicillin-containing LB-agar plates. Single colonies were picked, grown in overnight cultures in LB containing carbenicillin, miniprepped, and sequence verified. For site-directed mutagenesis, the pcDNA5/FRT_2xFLAG-METTL5 plasmid was PCR-amplified with primers introducing the specific base pair mutations to generate P127A/P128A (2A), G61D, D121G. Constructs were DpnI digested and transformed into NEB 10-beta competent cells. Plasmids were sequence validated.

### Construction of stable cell lines

Stable integration of 2xFLAG-METTL5 WT and METTL5 variants into two 293 METTL5 KO clones (KO1 and KO2) or the parental 293 cells were generated according to the manufacturer’s protocol (Thermo Fisher Scientific). Specifically, 293 cells were transfected with 0.2 μg pcDNA5/FRT-2xFLAG-METTL5 and 1.8 μg pOG44 plasmids with Lipofectamine 3000 according to manufacturer’s instructions. To select for hygromycin resistance, cells were treated with 100 μg/mL Hygromycin B (Invitrogen) for 10-14 days. Single colonies were collected and expanded. Transgene expression was confirmed by western blot using an antibody to METTL5 (Proteintech 16791-1-AP) at a 1:500 dilution.

### Western blot

Cells were scraped and collected in ice-cold 1xPBS and centrifuged at 1000g for 8 min at 4°C. Cell pellets were lysed in 3 pellet volumes of lysis buffer (50 mM Tris pH 7.4, 300 mM NaCl, 1% NP-40, 0.25% deoxycholate, 1 mM DTT, and 1x SigmaFast protease inhibitor [Sigma-Aldrich]) for 30 min on ice and centrifuged for 20 min at 20,000 x g at 4°C. Protein concentrations were calculated by Pierce 660 nm Protein Assay (Thermo Fisher Scientific) to normalize protein loading. Protein samples were loaded onto 12% SDS-Polyacrylamide gels (12% separating gel [12% acrylamide, 375 mM Tris pH 8.8, 0.1% SDS, 0.1% APS, 0.1% TEMED], 4% stacking gel [4% acrylamide, 125 mM Tris pH 6.8, 0.1% SDS, 0.1% APS, 0.1% TEMED]) using 1x Tris-Glycine running buffer (25 mM Tris, 192 mM glycine, 0.1% SDS) for 30 min at 60V then 1 h 45 min at 140V. Protein was transferred to nitrocellulose membranes by semidry transfer at 17V for 45 min with 2x NuPage Transfer Buffer (50 mM Bicine, 50 mM Bis–Tris, 2 mM EDTA, pH 7.2) and 10% methanol. Membranes were blocked for 30 min in 1x Tris-buffered saline (TBS) with 5% dry milk and incubated overnight at 4°C in 1x TBST (1x TBS with 0.1% Tween-20) with diluted primary antibodies. After incubation in primary antibodies, membranes were washed three times for 5 min in 1x TBST, incubated for 2 h at room temperature in secondary antibodies diluted in 1x TBST containing 5% dry milk, and imaged on a ChemiDoc MP Imaging System (Bio-Rad). Primary antibodies for METTL5 (Proteintech, 16791-1-AP), TRMT112 (Cell Signaling Technology, 61521S), ODC1 (Cell Signaling Technology, 52238S), SMOX (Invitrogen, PA5-100112), AMD1 (Invitrogen, PA5-31540), SMS (Invitrogen, MA544855), PAOX (Invitrogen, PA5-25758), and SRM (Invitrogen, PA5-97864) were used at a 1:500 dilution. Primary antibodies for β-tubulin (Cell Signaling Technology, 86298), GPX4 (Cell Signaling Technology, 52455S), SLC7A11 (Cell Signaling Technology, 12691S), SAT1 (Cell Signaling Technology, 61586S), ZCCHC4 (Cell Signaling Technology, 64933S), Hypusine (Millipore Sigma, ABS1064-I), eIF5A (Cell Signaling Technology, 20765), and METTL3 (Abcam, ab195352) were used at a 1:1000 dilution. Primary antibody for GAPDH (Cell Signaling Technology, 5174) was used at a 1:10,000 dilution. Secondary antibodies donkey anti-Rabbit IgG DyLight 800 and donkey anti-Mouse IgG DyLight 680 (Invitrogen) were used at a 1:5000 dilution.

### RNA extraction

Total RNA was extracted from cells using TRIzol (Invitrogen) according to the manufacturer’s suggestions. After the addition of TRIzol, 20% volume of chloroform was added, and samples were vigorously shaken for 30 s and incubated at room temperature for 3 min. Samples were centrifuged at 12,000 x g for 15 min at 4°C for phase separation. The aqueous layer was transferred to new tubes followed by the addition of 50% original TRIzol volume of isopropanol and 1 μL GlycoBlue (Thermo Fisher Scientific). Samples were incubated for 10 min at room temperature to precipitate RNA and then centrifuged at 15,000 x g for 15 min at 4°C. Pelleted RNA was washed in 80% ethanol, centrifuged at 10,000 x g for 5 min at 4°C, dried, and resuspended in RNase free water.

### RT-qPCR

For cDNA synthesis, 500 ng RNA was combined with iScript Reverse Transcription Supermix for RT-qPCR (Bio-Rad) according to manufacturer’s instructions. 1 μL of 1:5 diluted cDNA was used for qPCR with 5 μL SsoAdvanced Universal SYBR Green Supermix (Bio-Rad) and 200 nM forward/reverse primer mix in 10 μL with a Bio-Rad CFX96 Real-Time PCR System (Bio-Rad). Reactions were performed in triplicate for each sample and abundances were calculated using the 2^−ΔΔCT^method normalized to housekeeping genes *HPRT1, GAPDH,* or *ACTB*. Primer sequences are listed in Supp. Table 5.

#### LC-MS/MS

Liquid chromatography–tandem mass spectrometry was performed as previously described [73] . Specifically, 100 ng of total RNA or polyA-selected RNA, selected using the Dynabeads mRNA DIRECT Purification kit (Invitrogen) was digested in 50 mM Tris–HCl (pH 6.5) and 2 mM MgCl2 buffer with 10 U Benzonase (Millipore-Sigma, E8263-5KU), 0.1 U alkaline phosphatase (Millipore-Sigma, P5521-2KU), and 1 U phosphodiesterase I (Millipore-Sigma, P3243-1VL) in 50 μL of total reaction volume for 3 h at 37°C. Samples and pure nucleoside standards (G, A, and m^6^A) were centrifuged at 10,000 × g for 1 min through Millex 0.22 μm syringe filters (Millipore, SLGVR04NL). Liquid chromatography separation was performed on a Shim-pack GIST C18 2 μm, 2.1 × 50 mm column (Shimadzu, 227-30001-02) using a gradient of 0.1% aqueous formic acid to 50% methanol with 0.1% formic acid over 8 min at 400 μl/min. Mass spectrometry was performed with a Shimadzu LCMS-8060 Triple Quadrupole Mass Spectrometer. Specific nucleoside to base transitions (284.3>152.2 for G, 268.3>136.25 for A, 282.3>150.15 for m^6^A) and retention times (2.5 min for G, 2.0 min for A, 3.7 min for m^6^A) were used to quantify nucleosides. Nucleoside concentration in each sample was determined by comparing sample measurements to nucleoside standards of known concentration. The percent m^6^A was determined by m^6^A over guanosine averaged across three injections. A mock digestion consisting of only the digestion buffer was used to control for nucleoside contamination. Data analysis was performed with LabSolutions 5.97 Realtime Analysis and PostRun, and with LabSolutions Insight Version 3.7.

### Cell growth assays

Cell proliferation was assessed using the CyQUANT Cell Proliferation Assay (Invitrogen) according to the manufacturer’s protocol. To compare cell viability of WT or METTL5 KO cells, 10,000 cells were seeded in 96-well plates and harvested after 24, 48, 72, and 96 h and frozen at -80°C. Cells were also harvested 4 h after seeding as time 0 to normalize for differences in seeding numbers. To quantify cell viability, cells were lysed with 200 μL lysis buffer, incubated for 5 min, and fluorescence was read using a SpectraMax iD3 microplate reader (Molecular Devices). 6 technical replicates were used per condition.

### Colony formation assays

150 cells were plated in each well of a 6-well plate and grown for 14 days. U87 cells were treated with DMSO, 5 uM, or 10 uM erastin for 14 days (Fisher Scientific, 3296005MG). After 14 days, cells were fixed and stained with 1 mL of 0.5% crystal violet, 25% methanol for 20 mins at room temperature, washed with MilliQ water, and imaged.

### Fragment purification

Total RNA was purified from 293, HeLa, and U87 cells using TRIzol (Invitrogen) according to the manufacturer’s suggestions. 50 μg of total RNA was combined with 10 μg biotinylated DNA probe complementary to the target 18S rRNA region (Supp. Table 5) in hybridization buffer (250 mM HEPES pH7, 500 mM KCl) in 150 μL reaction volume. The mixture was incubated at 90°C for 7 min then cooled slowly to room temperature over 2.5 hr. After hybridization, 1 μg RNase A (Thermo Fisher Scientific) was added to digest single-strand RNA and incubated at 37°C for 30 mins, followed by addition of 30 units of Mung Bean Nuclease with 1x Mung Bean Nuclease Buffer and incubation at 37°C for 30 min. 20 μL Streptavidin T1 beads (Invitrogen) per sample were washed three times with 2.5x IP buffer (375 mM NaCl, 125 mM Tris pH7.9, 0.25% NP-40) and resuspended in 100 μL 2.5x IP buffer. The hybridized RNA-DNA mix was combined with the resuspended beads and rotated for 1 hr at 4°C. The mixture was washed 3 times in 1x IP buffer (150 mM NaCl, 50 mM Tris pH 7.9, 0.1% NP-40), 2 times in nuclease-free water, and then resuspended in 30 μL nuclease-free water. To denature RNA from the DNA probe, the resuspended beads were heated at 70°C for 5 min, quickly placed on ice, then on a magnet to collect the supernatant containing RNA. 10 μL of reaction was used for LC-MS/MS.

### Metabolomics

293 KO2 + WT or KO2 cells were plated in 6-well plates to reach 70% confluency after 48 hr. Growth media was replaced with ^13^C glucose (25 mM ^13^C glucose, 10% dialyzed FBS, 1 mM sodium pyruvate in DMEM lacking glucose), ^13^C glutamine (4 mM ^13^C glutamine, 10% dialyzed FBS, 1 mM sodium pyruvate in DMEM lacking glutamine,), media, or unlabeled media (25 mM ^12^C glucose or 4 mM ^12^C glutamine, 10% dialyzed FBS, 1 mM sodium pyruvate), and incubated for 2, 4, 8, or 24 h. 3 wells per medium without cells served as no-cell controls. Cells were harvested following 2, 4, 8, or 24 h incubation in labeled or unlabeled-media. First, 200 μL media was removed from each well. The media samples were centrifuged at 10,000 x g for 2 min at 4°C, then flash frozen in liquid nitrogen. The remaining media was aspirated from each plate and cells were washed twice with ice cold 0.9% NaCl. Cells on the plate were snap frozen in liquid nitrogen and sent to the Van Andel Institute for further metabolomics analysis along with the supernatant media for each sample. Additional 293 lines (KO1 and rescue lines), HeLa, and U87 cells were plated in 6-well plates in regular complete growth media, harvested after 24 h, and sent to the Van Andel Institute for metabolomics analysis. Stable isotope labeling analysis was performed as described in [74].

### Proteomics

Proteomics on 293 (KO2 + WT and KO2), HeLa (WT and METTL5 KO), and U87 (WT and KO1) cell lines using solution digestion and label-free data-independent acquisition (DIA). Cell pellets were frozen after washing in 1x PBS and shipped to MS BioWorks, LLC (Ann Arbor, MI) on dry ice. For processing, pellets were washed 3 times with 1x PBS and lysed in 8M urea, 50mM Tris HCl, pH 8.0, 1X Roche Complete Protease Inhibitor. After lysis, samples were sonicated using an amplitude of 35-40% with 1 s pulses on and off for 20 s. Lysates were centrifuged at 14,000 x g. The supernatant was transferred to a new tube and quantified using Qubit. 50 μg of each sample plus the pool of all samples were reduced in 12 mM DTT for 1 h at RT, then alkylated in 15 mM iodoacetamide for 1 h at RT. Samples were digested in trypsin overnight at 37°C. Each sample was acidified to 0.3% TFA and subjected to SPE using Waters μHLB. 500 ng per sample was analyzed by LC/MS with a ThermoFisher Vanquish Neo UPLC system interfaced to a ThermoFisher Orbitrap Astral. Peptides were loaded on a column and eluted over a 75μm analytical column at 350 nL/min; heated to 55°C with a 30min gradient. The mass spectrometer was operated in data-independent mode. Full scan MS data (240,000 FWHM resolution) from m/z 380-980 was followed by 300 x 2m/z precursor isolation windows; products were acquired in the Astral at 40,000 FWHM resolution. The maximum ion injection time (IIT) was set to 3.5ms for DIA; the NCE was set to 25. An injection of the pool was included at the start and end of the batch. DIA data were analyzed using DIA-NN (v2.3.1).

### RNA-seq

For 293, HeLa, and U87 RNA-seq, total RNA was collected for three biological replicates per cell line. Libraries were prepared after ribosomal RNA depletion by the Yale Center for Genome Analysis (YCGA). Paired-end 100 bp sequencing was performed on a NovaSeq X Plus instrument with 25 million read pairs. For 293 and HeLa RNA-seq analysis, the reads were trimmed for quality using trimmomatic [75] to account for the sequencing and library primers, length, and quality. The trimmed reads were aligned to the GRCh38 reference genome from UCSC using HISAT2 [76]. The alignment files were used to generate gene count matrices using HTSeq [77]. The count matrices were then analyzed using DESeq2 [78]. For U87 RNA-seq analysis, reads were trimmed using Trimmomatic (version 0.39) [75], aligned to GRCh38 using STAR (version 2.7.11a) [79], and counts determined using Salmon (version 1.4.0) [80].

Differential expression analysis was performed using DESeq2 [78]. An adjusted P-value of 0.05 was considered significant. Pathway analysis was performed using ShinyGO 0.77 [81].

### Flow Cytometry

For lipid peroxide detection, cells were treated with 10 μM erastin and/or 5 μM spermidine for 24 h, then stained with boron-dipyrromethene 581/591 undecanoic acid (BODIPY 581/591 C11) (1.5 µM) for 20 min at 37°C. Cells were then collected and washed with HBSS, then resuspended in fresh HBSS. Fluorescence intensity was captured on a BD LSR Fortessa X20 flow cytometer with an excitation/emission wavelength of 488/530 nm. For total ROS detection, cells were treated with 0 μM, 10 μM, or 20 μM spermidine for 24 h, then collected and washed with 1X PBS, then resuspended in PBS containing 5 μM DCFH-DA for 30 min at room temperature (∼25°C) (protected from light). The cells were washed with PBS, then resuspended in fresh PBS prior to analysis. Fluorescence intensity was captured on a BD LSR Fortessa X20 flow cytometer with an excitation/emission wavelength of 488/530 nm.

## Data availability

Raw and processed data files from all high throughput sequencing and proteomics experiments have been deposited in appropriate databases (NCBI GEO, PRIDE), and will be released on or before final publication.

## Acknowledgements

We would like to thank all members of the Nachtergaele lab for valuable discussion and Fabian Menges and the Yale Chemical and Biophysical Instrumentation Center (RRID:SCR_021738) for mass spectrometry support. We would also like to thank the Yale Centers for Genome Analysis and Research Computing for support with RNA sequencing and analysis, and the Science Hill Flow Cytometry facility at Yale University for their services. This work was supported by an NIGMS MIRA award (R35GM146919) and a Child Health Research Award from the Charles H. Hood Foundation to S.N.. C.D.W and A.B. were previously supported by T32GM148332, and T.M.J. was supported by an award from the American Cancer Society Center for Innovation in Cancer Research Training. Research reported in this publication was also supported by the National Institute of General Medical Sciences of the National Institutes of Health under award number 1S10OD030363-01A1 (Yale Center for Genome Analysis). Mass spectrometry equipment was purchased with funds from Yale University and NSF MRI grant CHE-1828190. pSpCas9(BB)-2A-Puro (PX459) V2.0 was a gift from Feng Zhang (Addgene plasmid # 62988 ; http://n2t.net/addgene:62988 ; RRID:Addgene_62988)

