## Supplementary Information for "METTL5 regulates polyamine levels in response to S-adenosylmethionine availability"

*To whom correspondence should be addressed: sigrid.nachtergaele@yale.edu


### Supplementary information associated with this manuscript:

Supplementary Figures 1-4
Supplementary Table 1. Data table from unbiased metabolomics screen.
Supplementary Table 2. Data tables from targeted, polyamine metabolomics analyses.
Supplementary Table 3. Differential expression analysis using DEseq2 from METTL5 cell lines.
Supplementary Table 4. Data table with proteomics data from METTL5 cell lines.
Supplementary Table 5. Oligonucleotide sequences and antibody information.

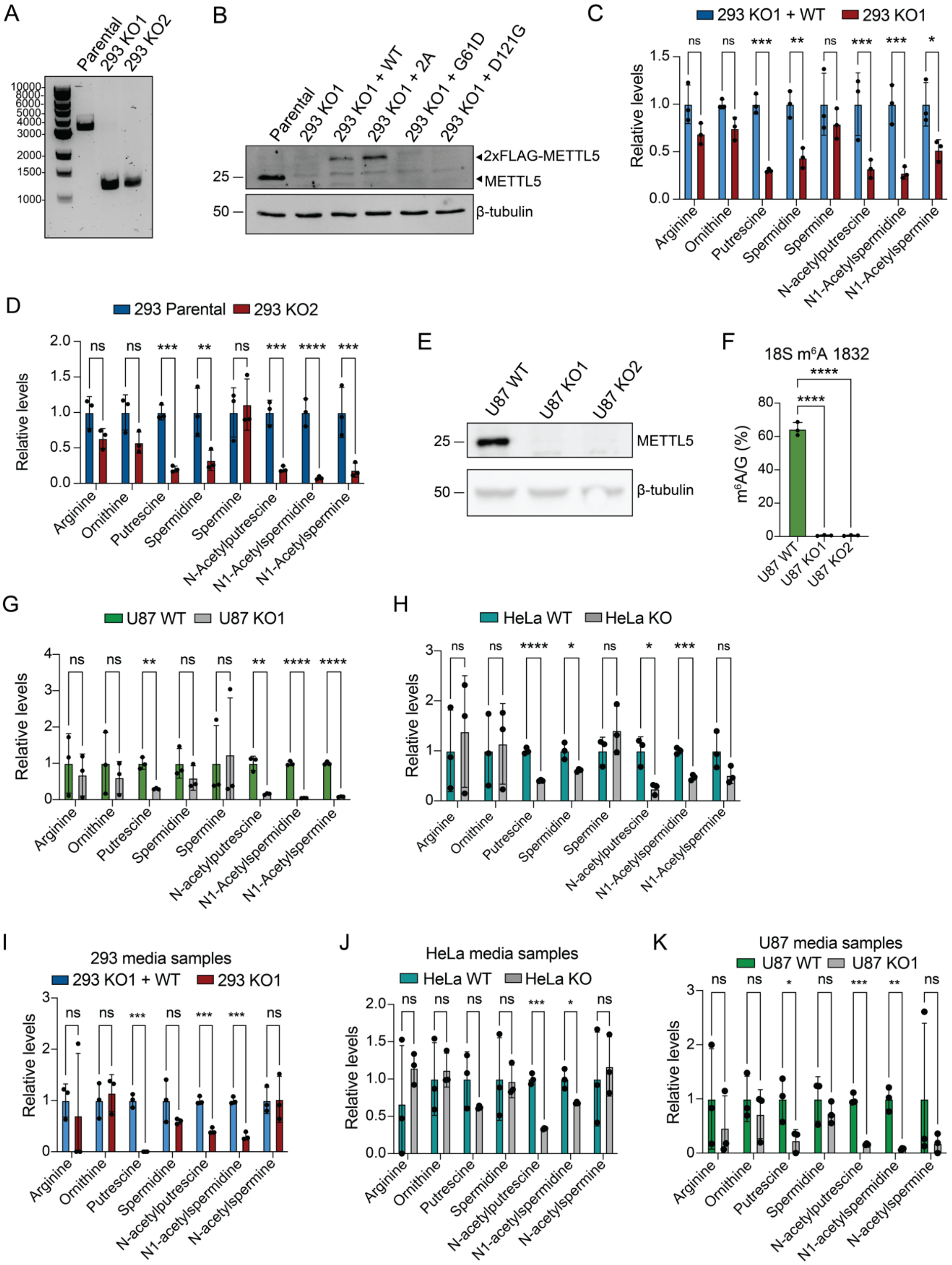



**Supp. Figure 1. Polyamine levels are reduced with METTL5 depletion in multiple cell lines**
(A) Genomic PCR validation of the deleted region in 293 METTL5 KO lines demonstrating expected deletion. (B) Western blot analysis of METTL5 protein expression in 293 parental,

KO1, and rescue lines with introduced 2xFLAG-METTL5 WT, catalytically dead METTL5 (2A), and patient-derived METTL5 mutations (G61D and D121G) in the Flp-In locus of the METTL5 KO1 clone. β-tubulin serves as a loading control. (C) Polyamine levels in 293 KO1 + WT and KO1 cells. Total metabolite pool sizes are shown normalized to the mean of the KO1 + WT group. Analyzed by unpaired two-tailed t-test for each polyamine ($n = 3$). (D) Polyamine levels in 293 Parental and KO2 cells. Total metabolite pool sizes are shown normalized to the mean of the 293 Parental group. Analyzed by unpaired two-tailed t-test for each polyamine ($n = 3$). (E) Western blot analysis of METTL5 protein expression in U87 WT or METTL5 KO cells. GAPDH serves as a loading control. (F) LC-MS/MS of $m^6A$ levels normalized to guanosine of a 40mer RNA fragment surrounding the 18S $m^6A$ site isolated from U87 WT or KO cells. Analyzed by one-way ANOVA with Dunnett's multiple comparisons test, comparing each to U87 WT ($n = 3$). (G) Polyamine levels in U87 WT and U87 KO1 cells. Total metabolite pool sizes are shown normalized to the mean of the U87 WT group. Analyzed by unpaired two-tailed t-test for each polyamine ($n = 3$). (H) Polyamine levels in HeLa WT and HeLa KO cells. Total metabolite pool sizes are shown normalized to the mean of the HeLa WT group. Analyzed by unpaired two-tailed t-test for each polyamine ($n = 3$). (I) Polyamine levels from the media of 293 KO1 + WT and 293 KO1 cells. Total metabolite pool sizes are shown normalized to the mean of the 293 KO1 + WT group. Analyzed by unpaired two-tailed t-test for each polyamine ($n = 3$). (J) Polyamine levels from the media of U87 WT and U87 KO1 cells. Total metabolite pool sizes are shown normalized to the mean of the U87 WT group. Analyzed by unpaired two-tailed t-test for each polyamine ($n = 3$). (K) Polyamine levels from the media of HeLa WT and HeLa KO cells. Total metabolite pool sizes are shown normalized to the mean of the HeLa WT group. Analyzed by unpaired two-tailed t-test for each polyamine ($n = 3$). Bars show mean ± s.d. ****$p < 0.0001$, ***$p < 0.001$, **$p < 0.01$, *$p < 0.05$; ns, not significant.

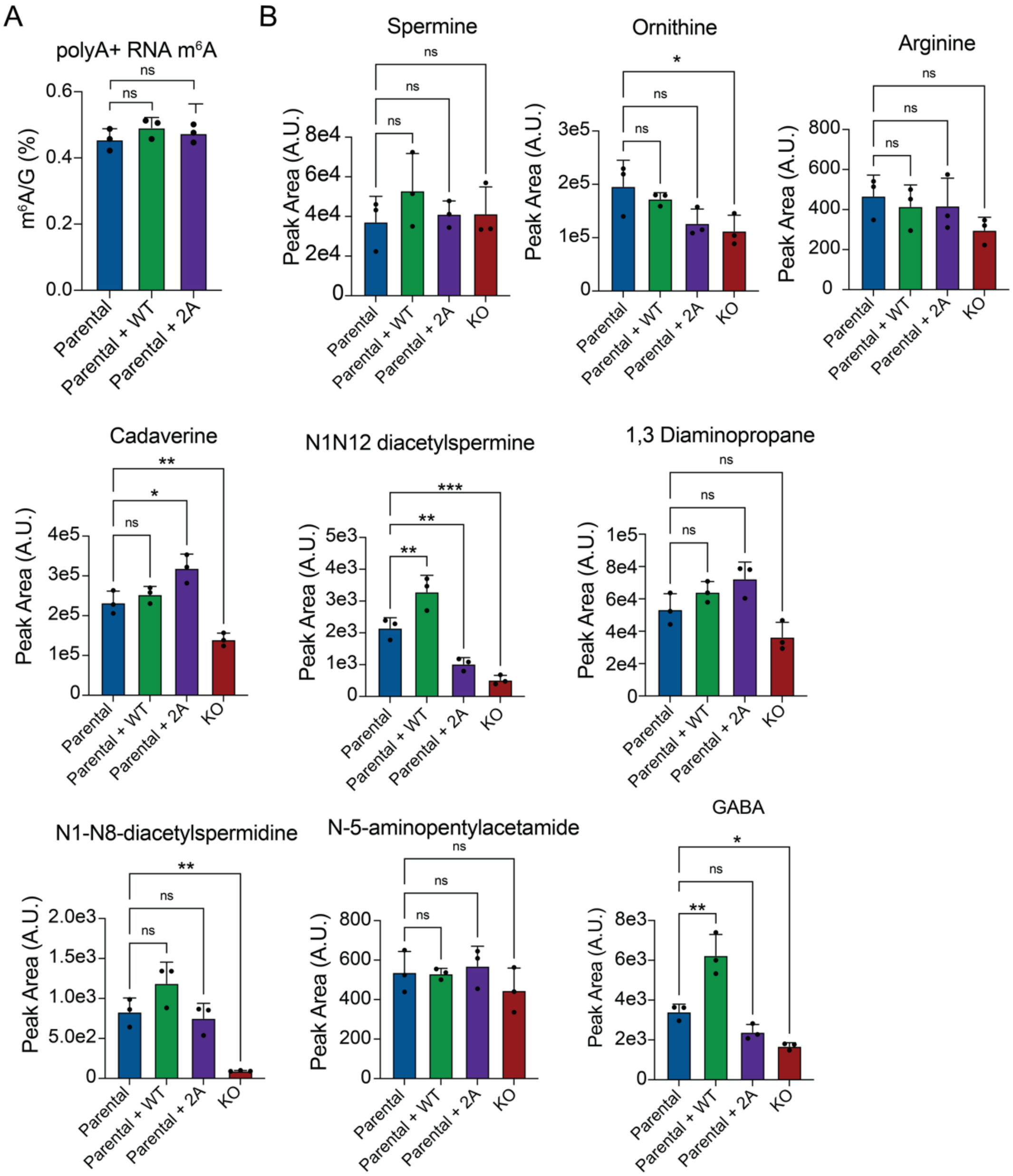


**Supp. Figure 2. Polyamine levels measured in 293 overexpression cell lines**

(A) LC-MS/MS of $m^6A$ levels normalized to guanosine of mRNA purified by polyA selection from 293 Parental, Parental + WT, or Parental + 2A cells. Analyzed by one-way ANOVA with Dunnett's multiple comparisons test, comparing each to Parental ($n = 3$). (B) Polyamine levels in 293 Parental, Parental + WT, Parental + 2A, and METTL5 KO2 cell lines. Total metabolite pool sizes are shown. Analyzed by one-way ANOVA with Dunnett's multiple comparisons test, comparing each to Parental ($n = 3$). Bars show mean ± s.d. ****$p < 0.0001$, ***$p < 0.001$, **$p < 0.01$, *$p < 0.05$; ns, not significant.

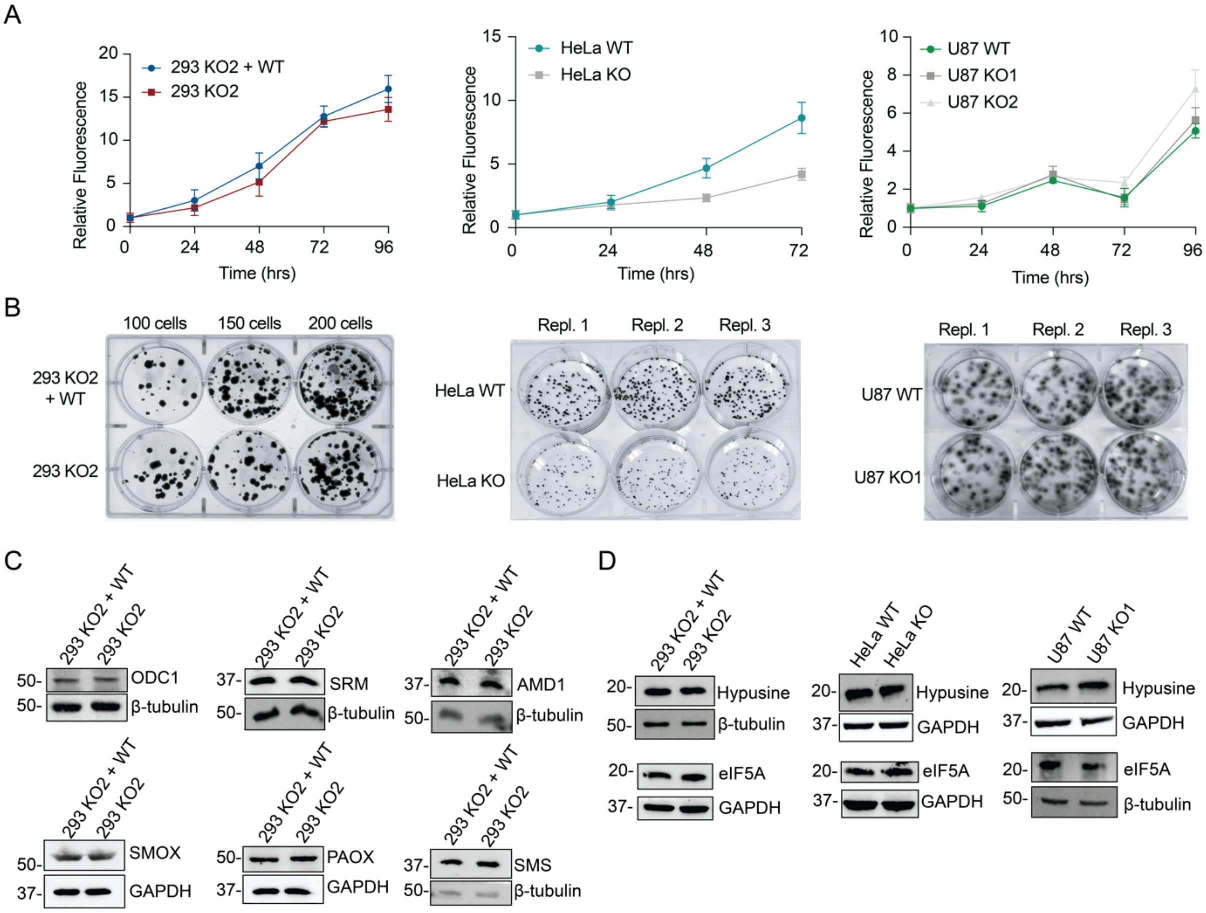


**Supp. Figure 3. Effects of METTL5 depletion on cell growth and proteins involved in the polyamine pathway.**

(A) Cell proliferation of 293 KO2 + WT or KO2, HeLa WT or KO, or U87 WT or KO cells measured over time by CyQUANT cell proliferation assay ($n = 6$). (B) Colony formation assays of 293 KO2 + WT or KO2, HeLa WT or KO, or U87 WT or KO cells measured over 14 days. (C) Western blot analysis of enzymes in the polyamine pathway (ODC1, SRM, AMD1, SMOX, PAOX, and SMS) in 293 KO2 + WT or KO2 cells. GAPDH or β-tubulin were used as loading controls. (D) Western blot analysis of hypusinated and total eIF5A levels in 293 KO2 + WT or KO2 (left), HeLa WT or KO (middle), or U87 WT or U87 KO1 (right). GAPDH or β-tubulin were used as loading controls.

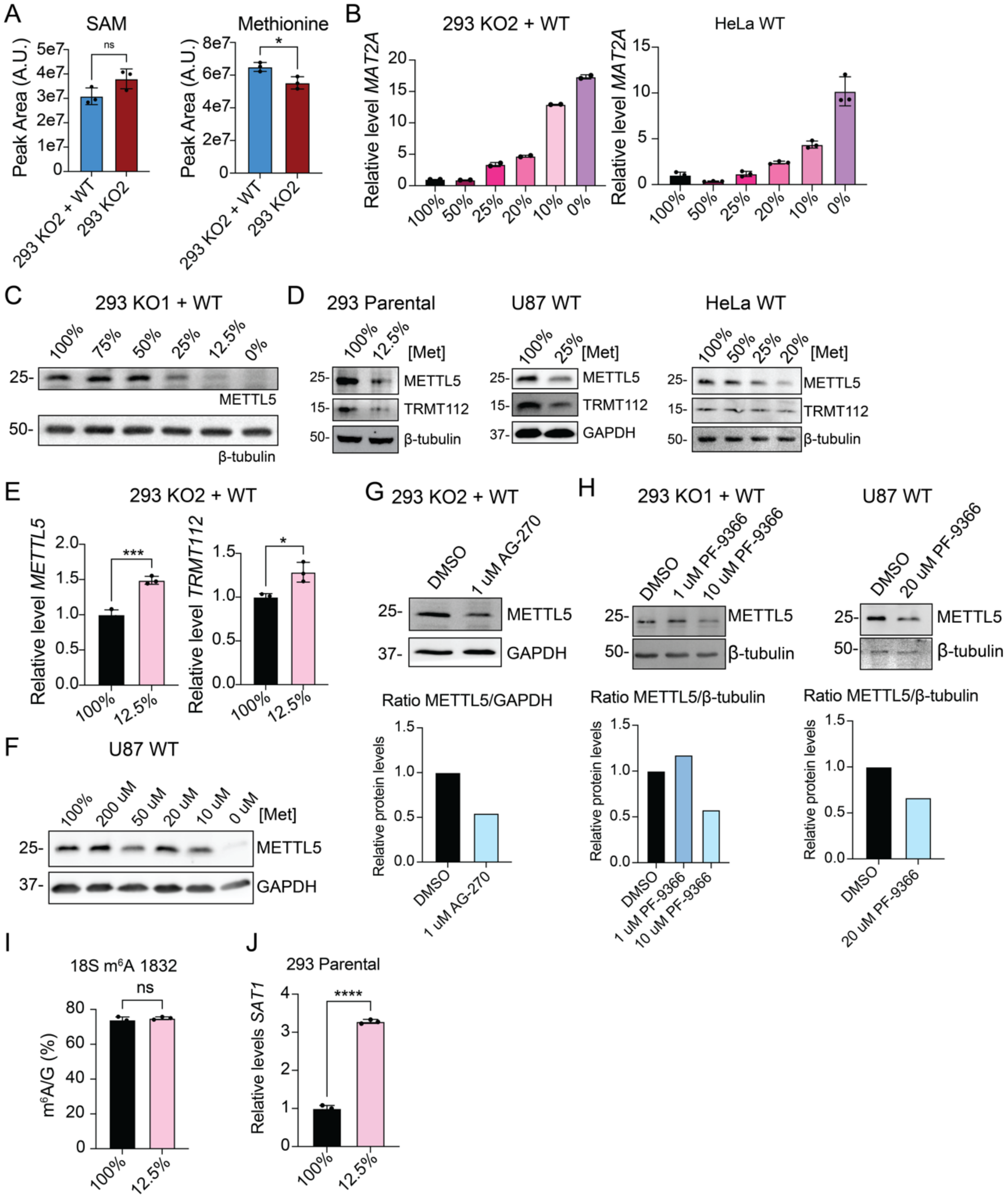



**Supp. Figure 4. METTL5 expression decreases with reduced methionine and SAM levels**
(A) SAM (left) and Methionine (right) levels in 293 KO2 + WT and KO2 cells after 24 h $^{13}C$-glucose labeling. Total metabolite pool sizes are shown. Analyzed by unpaired two-tailed t-test ($n = 3$). (B) *MAT2A* mRNA fold change in 293 KO2 + WT (left) or HeLa (right) cells grown in media containing 100%, 50%, 25%, 20%, 10%, or 0% methionine compared to complete DMEM media for 48 h using *HPRT1* as an internal control ($n = 3$). (C) Western blot analysis of METTL5 protein expression in 293 KO1 + WT cells grown in media containing 100%, 50%,

25%, 20%, 10%, or 0% methionine compared to regular complete DMEM media for 48 h. β-tubulin serves as the loading control. (D) Western blot analysis of METTL5 or TRMT112 protein expression in 293 Parental cells (left) grown in 100% or 12.5% methionine-containing media for 48 h, U87 WT cells (middle) grown in 100% or 25% methionine-containing media for 48 h, or HeLa cells (right) grown in 100%, 50%, 25%, or 20% methionine-containing media for 48 h. β-tubulin serves as a loading control. (E) *METTL5* mRNA (left) or *TRMT112* mRNA (right) fold change in 293 KO2 + WT cells grown in media containing 100% or 12.5% methionine compared to regular complete DMEM media for 48 h using *HPRT1* as an internal control. Analyzed by unpaired two-tailed t-test ($n = 3$). (F) METTL5 expression in U87 WT cells grown in 0% methionine media supplemented with the indicated concentrations of methionine for 48 hours. (G) Western blot analysis of METTL5 protein expression in 293 KO2 + WT cells treated with 1 μM AG-270 for 72 h. GAPDH serves as a loading control. (Right) Western blot quantification of the ratio of METTL5 to GAPDH signal intensity. (H) Western blot analysis of METTL5 protein expression in 293 KO1 + WT cells treated with 1 μM or 10 μM PF-9366 for 48 h. (Right) Western blot analysis of METTL5 protein expression in U87 WT cells treated with 20 μM PF-9366 for 48 h. β-tubulin serves as a loading control.(Bottom) Western blot quantification of the ratio of METTL5 to β-tubulin signal intensity. (I) LC-MS/MS of $m^6A$ levels normalized to guanosine of a 40mer RNA fragment surrounding the 18S $m^6A$ site isolated from 293 Parental cell lines grown in 100% or 12.5% methionine-containing media for 48 h. Analyzed by unpaired two-tailed t-test ($n = 3$). (J) *SAT1* mRNA fold change in 293 Parental cells grown in media containing 100% or 12.5% methionine compared to regular complete DMEM media for 48 h using *HPRT1* as an internal control. Analyzed by unpaired two-tailed t-test ($n = 3$). Bars show mean ± s.d. ****$p < 0.0001$, ***$p < 0.001$, **$p < 0.01$, *$p < 0.05$; ns, not significant.
